# A pathway connecting vlPAG somatostatin neurons to raphe magnus serotonergic neurons sets spinal nociceptive gain

**DOI:** 10.64898/2026.12.26.776828

**Authors:** Juliette Viellard, Franck Aby, Nanci Winke, Rabia Bouali-Benazzouz, Stéphane Valerio, Abdelhamid Benazzouz, Cyril Herry, Pascal Fossat

**Affiliations:** Université de Bordeaux, Institut des Maladies Neurodégénératives, CNRS UMR 5293. Bordeaux, France; APATEYA, SAS.; Université de Bordeaux, Neurocentre Magendie, INSERM U1215. Bordeaux, France; Aquineuro, SAS

## Abstract

Descending control of pain relies on neural circuits that set nociceptive gain at the level of the dorsal horn of the spinal cord (DHSC). A balance between inhibitory and facilitatory descending influences allows proper perception of painful stimuli. Here we provide evidence that a single circuit, originating from the ventrolateral periaqueductal grey (vlPAG) and relaying onto serotonergic neurons of the nucleus raphe magnus (5-HT^NRM^) that project to the DHSC, can operate in either a facilitatory or an inhibitory manner depending on the state of spinal inhibition. We show that optogenetic activation of somatostatin neurons of the vlPAG (SST^vlPAG^) produces mechanical and thermal hypersensitivity, whereas their inhibition promotes mechanical and thermal analgesia. These manipulations bidirectionally modulate the responses of nociceptive-specific (NS) and wide-dynamic-range (WDR) neurons of the DHSC through a polysynaptic pathway. Anatomically, SST^vlPAG^ terminals are abundant in the NRM and contact DHSC-projecting 5-HT neurons, some of them at gephyrin-positive sites, and blocking GABA_A_ receptors in either the NRM or the DHSC reduces the facilitation. Finally, by disrupting chloride homeostasis with the Cl− cotransport blocker furosemide, we inverted the SST^vlPAG^ → 5-HT^NRM^ facilitation into inhibition. These results clarify how descending pathways gate nociceptive inputs at the DHSC.

**Highlights:**

- Optogenetic activation of SST^vlPAG^ neurons produces mechanical and thermal hypersensitivity, and their inhibition produces analgesia.
- SST^vlPAG^ manipulation bidirectionally scales C-fibre-evoked responses and wind-up of NS and WDR dorsal horn neurons.
- SST^vlPAG^ axons reach the NRM and contact spinally projecting 5-HT neurons, some of them at gephyrin-positive sites.
- GABA_A_ receptor blockade in the NRM or in the dorsal horn reduces the SST^vlPAG^-evoked facilitation.
- Disrupting spinal chloride homeostasis with furosemide inverts the SST^vlPAG^ and 5-HT^NRM^ influences in opposite directions.

## Introduction

Pain is not a faithful readout of peripheral input. The same stimulus can be excruciating or go unnoticed depending on context, implying dedicated machinery that sets the gain of nociceptive transmission^1,2^. Stress, fear and expectation suppress pain through this machinery^3^, whereas anxiety and negative affect amplify both perceived intensity and spinal responses^4^. A persistent bias toward facilitation, and the loss of endogenous inhibitory capacity, are now considered contributors to chronic pain^5^. This descending control is exerted on the dorsal horn of the spinal cord (DHSC), where nociceptive-specific (NS) and wide-dynamic-range (WDR) neurons integrate afferent inputs^6^. Descending fibres act on these neurons largely indirectly, through local GABAergic and glycinergic interneurons^7,8^. The valence of descending control is therefore not fixed by the projection itself but depends on the integrity of spinal inhibition which, when disturbed, turns into neuropathic states through a loss of KCC2 and chloride gradient degradation^9,10^.

The best-characterized descending pathway links the periaqueductal grey (PAG) to the rostral ventromedial medulla^1^. The PAG integrates prefrontal, amygdalar and hypothalamic input but in turns, has few spinal projections thus needing a medullary relay^2^. The description of ON and OFF cells established that the relay is bidirectional, facilitating as well as suppressing spinal transmission^11^. Its serotonergic core, the nucleus raphe magnus (NRM), is the principal source of descending 5-HT to the dorsal horn^12^. The ventrolateral PAG (vlPAG) contains intermingled GABAergic and glutamatergic neurons whose manipulation shifts nociceptive thresholds in opposite directions^13^. Among them, somatostatin (SST)-expressing neurons (SST^vlPAG^) form a distinct subpopulation. SST is a neuropeptide rather than a neurotransmitter, and it is expressed by inhibitory neurons in the cortex and by excitatory ones elsewhere; its phenotype in the midbrain has recently been resolved as mainly inhibitory^14,15,16^. SST^vlPAG^ has been recently shown to be involved in the control of nociception ^16,17^. NRM 5-HT neurons (5-HT^NRM^) project densely to the dorsal horn, where 5-HT acts as pro-nociceptive or antinociceptive depending on the level of activity and the receptor activated^18,19^. Accordingly, descending serotonin is antinociceptive in naive animals, but yet becomes proalgesic after nerve injury, a reversal attributable to spinal KCC2 hypofunction^20,21^. This places the nociceptive valence of the pathway in the spinal cord rather than in the NRM, but leaves open which supraspinal input engages this pathway.

We hypothesized that vlPAG SST neurons (SST^vlPAG^) project to the NRM and inhibit 5-HT neurons, placing a neural relay switch between the two nuclei. This predicts a testable relationship: SST^vlPAG^ activation should facilitate nociception when spinal inhibition is intact, and inhibit it once chloride homeostasis is disrupted. In each condition, SST^vlPAG^ and 5-HT activation should change the withdrawal threshold in opposite directions. We therefore set out to determine whether SST^vlPAG^ neurons modulate the gain of nociceptive transmission in the dorsal horn, whether they reach the NRM and contact spinally projecting 5-HT neurons there, whether the relay is GABAA-dependent, and whether the polarity of its spinal effect is set by chloride homeostasis rather than by the descending command itself.

## Results

### SST^vlPAG^ neurons adjust nociceptive gain during mechanical and thermal nociception

Recent studies demonstrated the role of SST^vlPAG^ in fear conditioning analgesia^16^, we here asked if this effect could be due to a modulation of nociceptive inputs. To this end, we used a virus-based approach to express the excitatory opsin ChR2 or inhibitory ArchT in SST^vlPAG^ neurons of SST-cre transgenic mice. We used the same transgenic mice expressing GFP alone as control. Optogenetic manipulation was achieved with two optic fibres bilaterally implanted in the vlPAG (Fig. 1a, c, e). Excitation of SST^vlPAG^ neurons (2 Hz, 5ms pulses, 488nm, 3 min) significantly reduced the mechanical paw withdrawal threshold, increased the number of withdrawals to a subthreshold filament and decreased the latency to withdraw following thermal challenge. By contrast, inhibition of SST^vlPAG^ induced an opposite effect, increasing mechanical threshold, decreasing the number of mechanical withdrawals to repetitive stimulations with a suprathreshold filament and increasing thermal latency (Fig. 1b, d). Finally, no change for any stimulation was observed in GFP mice (Figure 1f). These results show that SST^vlPAG^ neurons control the gain of nociceptive inputs, and that this effect is not modality dependent. It also suggests that SST^vlPAG^ not only participate in increasing pain sensitivity, i.e., hyperalgesia, but also allodynia as non-noxious stimuli induce a noxious response during optogenetic stimulations.

**Figure 1:**
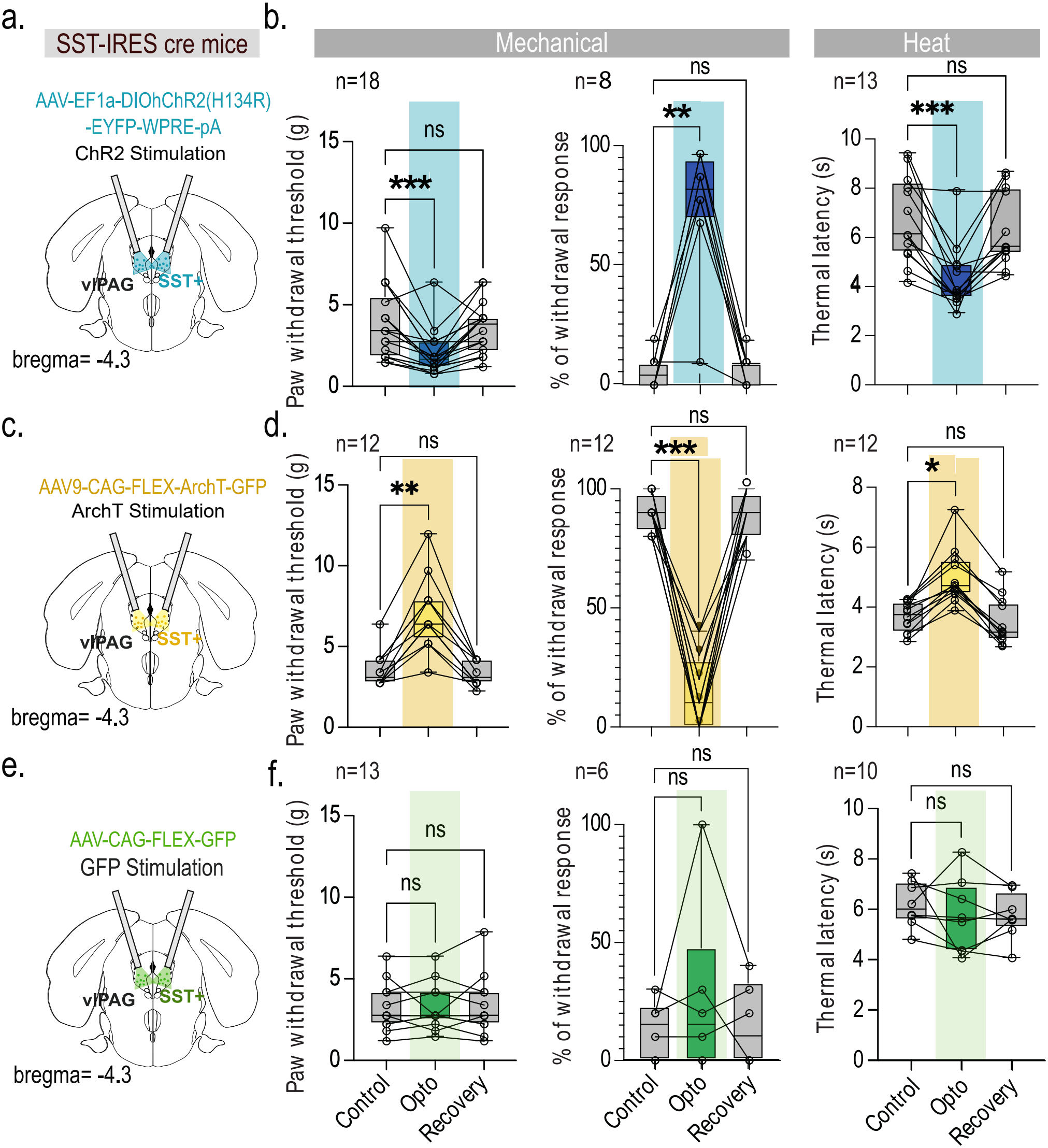
SST^vlPAG^ neurons adjust nociceptive gain during mechanical and thermal nociception. a. Viral strategy in the SST-IRES-Cre mouse line, with a coronal section showing viral infection of SST^vlPAG^ + cells (AAV-EF1a-DIO-hChR2(H134R)-EYFP-WPRE-pA) and the position of the two optic fibres (bregma −4.3 mm). **b.** Von Frey paw withdrawal threshold (SUDO method, left), percentage of withdrawal responses to five repeated applications of a subthreshold filament (middle) and thermal withdrawal latency (plantar test, right) in ChR2 mice with the light OFF (Control), ON (Opto, 488 nm, 2 Hz, 5 ms, 3 min) and OFF again (Recovery). n = 18, 8 and 13 mice; all mice were tested for their mechanical threshold, the two other tests being performed on a subset of the batches only. **c.** Same viral strategy with AAV9-CAG-FLEX-ArchT-GFP. **d.** Same three measures in ArchT mice, the middle panel using a suprathreshold filament. n = 12 mice. **e.** Same viral strategy with AAV-CAG-FLEX-GFP. **f.** Same three measures in GFP control mice. n = 13, 6 and 10 mice. Friedman test followed by Dunn’s multiple comparison test for the three measures. *P<0.05, **P<0.01, ***P<0.001, ****P<0.0001; ns, not significant.

### SST^vlPAG^ neurons modulate the excitability of dorsal horn neurons

To determine if spinal neuron excitability is modified by optogenetic manipulation of SST^vlPAG^ neurons, we performed single-unit extracellular recordings of DHSC neurons responding to peripheral electrical stimulation of the hind paw in anaesthetized mice (Fig. 2a). We isolated nociceptive neurons according to the presence of a C-fibre component firing between 80 and 300 ms after peripheral electrical stimulation (1 ms pulse). Two neuronal populations were identified: nociceptive-specific neurons (NS) with only a C-fibre component (Fig. 2b, upper panel) and wide-dynamic-range neurons (WDR) with A-beta, A-delta and C responses (Fig. 2b, lower panel). For NS neurons, optical excitation of SST^vlPAG^ neurons increased the nociceptive C-fibre component evoked by peripheral stimulation. For WDR neurons, optical excitation increased the A-delta (30-80 ms) and C-fibre (80-300 ms) components, while the A-beta component was unaffected. Moreover, with a subthreshold peripheral stimulation, evoking no spike, optogenetic excitation of SST^vlPAG^ neurons induced the appearance of a C-fibre component in both WDR and NS neurons (Fig. 2c). Because the electrical recruitment threshold of A-fibres is lower than that of C fibres, A-inputs were necessarily recruited at this intensity, yet no A-evoked response emerged. A uniform change in the intrinsic postsynaptic gain of the recorded neuron would be expected to affect all converging inputs; the selective emergence of the C-fibre component therefore places the facilitation upstream of the recorded DHSC neuron, on the nociceptive afferent pathway itself, rather than in its intrinsic excitability. Finally, we confirmed that optogenetic stimulation does not elicit direct depolarization of the recorded neurons as optogenetic activation of SST^vlPAG^ did not trigger spontaneous action potentials nor increase in spontaneous discharge frequency (Figure S1). To determine whether a postsynaptic component is also involved, we performed repetitive stimulation of the hind paw at low frequency and constant intensity. This triggers a short-term sensitization characterized by a progressive increase in neuronal response, also called wind-up^22^.

**Figure 2:**
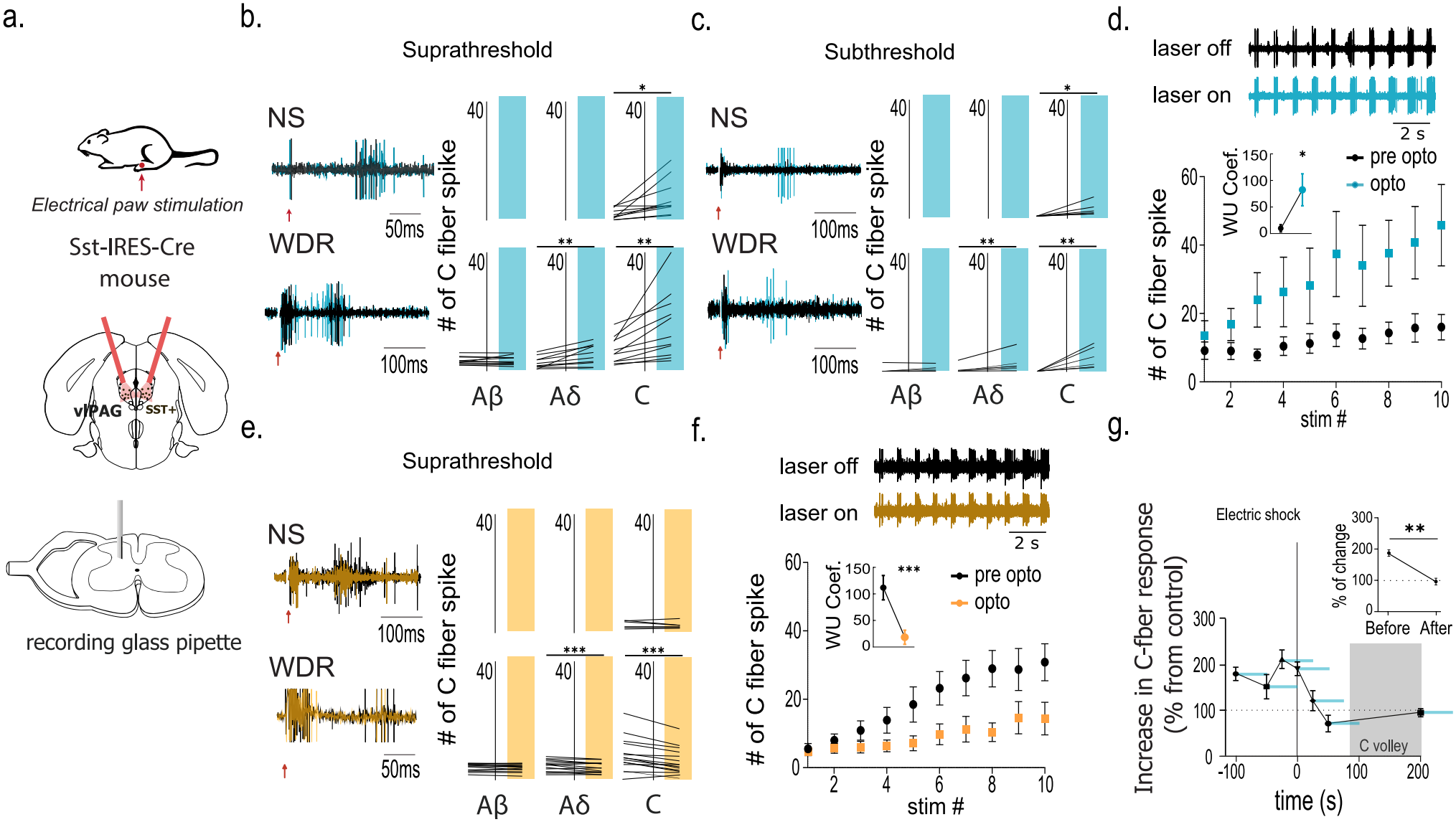
SST^vlPAG^ neurons bidirectionally modulate the responses of dorsal horn neurons to peripheral nociceptive input. a. Schematic of the electrical stimulation of the hind paw, of the optogenetic manipulation of SST^vlPAG^ + neurons and of the extracellular recording site in the dorsal horn of the spinal cord (DHSC). b. Suprathreshold electrical stimulation. Left: representative raw traces of a nociceptive-specific (NS, top) and a wide-dynamic-range (WDR, bottom) neuron during light OFF (black) and ChR2 activation of SST^vlPAG^ neurons (blue). Right: spike counts in the Aβ (4–30 ms), Aδ (30–80 ms) and C (80– 300 ms) latency windows during light OFF and ON. c. Subthreshold electrical stimulation, same presentation. A peripheral stimulation evoking no spike on its own unmasks a C-fibre component during S SST^vlPAG^ activation, in both NS and WDR neurons. d. Wind-up. Representative compressed traces of the first ten stimulations of a 1 Hz train with the laser off and on, above the C-fibre spike count per stimulation (mean ± SEM). Inset: wind-up coefficient. e. Suprathreshold electrical stimulation during ArchT inhibition of SST^vlPAG^ neurons, same presentation as in b (control in black, ArchT in gold). f. Wind-up before and during ArchT inhibition, same presentation as in d. Inset: wind-up coefficient. g. Effect of the timing of a single 50 ms photostimulation on the C-fibre response, expressed as percentage of control. The abscissa gives the onset of the illumination relative to the 1 ms electrical stimulation of the paw, negative values indicating that the light preceded it; the horizontal blue bars show the 50 ms illumination window for each timing and the vertical line the electrical stimulation. The grey band marks the C-fibre latency window (80– 300 ms), truncated at the end of the abscissa: facilitation is present whenever the illumination ends before the C-fibre volley reaches the dorsal horn, and absent once it overlaps it. Inset: responses pooled across the illuminations that preceded the electrical stimulation and those that followed it. n, neurons: b, 11 NS and 12 WDR; c, 6 NS and 10 WDR; d, 10; e, 6 NS and 14 WDR; f, 8; g, 3 to 7 per time point. In the ChR2 experiments (b, c, d, g) the WDR neurons were recorded in 11 mice and the NS neurons in 6 mice; the ArchT experiments (e, f) were performed in 7 further mice, the ChR2 and ArchT cohorts sharing no animal. Spike counts and wind-up coefficients were compared with Wilcoxon matched-pairs signed rank tests. *P<0.05, **P<0.01, ***P<0.001.

Wind-up amplitude was increased by optogenetic stimulation of SST^vlPAG^ neurons, indicating the presence of a postsynaptic component (Figure 2d). We performed optogenetic inhibition of SST^vlPAG^ neurons and showed that it reduces C-fibre-evoked activity in WDR neurons only (Figure 2e). Wind-up amplitude was also significantly reduced in WDR neurons (Figure 2f). By contrast, no effect was observed in mice injected with GFP alone for any stimulation protocol (Figure S2). Together, these results suggest that SST^vlPAG^ neurons tonically facilitate WDR neurons, with a pre and postsynaptic component. To determine the timing of the plasticity induced by excitation of SST^vlPAG^ neurons, we delivered a single 50 ms optogenetic illumination at different times relative to the 1 ms electrical stimulation of the hindpaw (Fig. 2g). C-fibre facilitation was obtained whenever the illumination began at or before the electrical stimulation, and was lost when it began after it (183.7 ± 10.8% of control for the illuminations preceding the stimulation, 21 measurements, versus 94.2 ± 10.0% for those following it, 12 measurements, Mann-Whitney P = 2.7 × 10⁻⁵). Since the C-fibre volley reaches the dorsal horn 80 to 300 ms after the paw stimulation, the facilitation therefore has to be in place several tens of milliseconds before the volley arrives. Such a requirement is incompatible with a direct monosynaptic action of SST^vlPAG^ neurons onto NS and WDR neurons and indicates that the facilitation is relayed, through a polysynaptic route, and/or a slower neuromodulatory mode of transmission. Finally, to determine whether the SST^vlPAG^ descending action on nociceptive gain is mediated through a brainstem relay, we placed the optogenetic fibre in the NRM in a separate group of mice. We found that SST^vlPAG^ terminal excitation induces a significant decrease in mechanical and thermal thresholds (Fig. 3a–b). Moreover, such stimulation increased NS and WDR responses to peripheral stimulation, indicating that SST^vlPAG^ facilitation acts through a relay in the NRM (Fig. 3c–d). Again, no effect was observed for any stimulation protocol in GFP mice (Fig S3).

**Figure 3:**
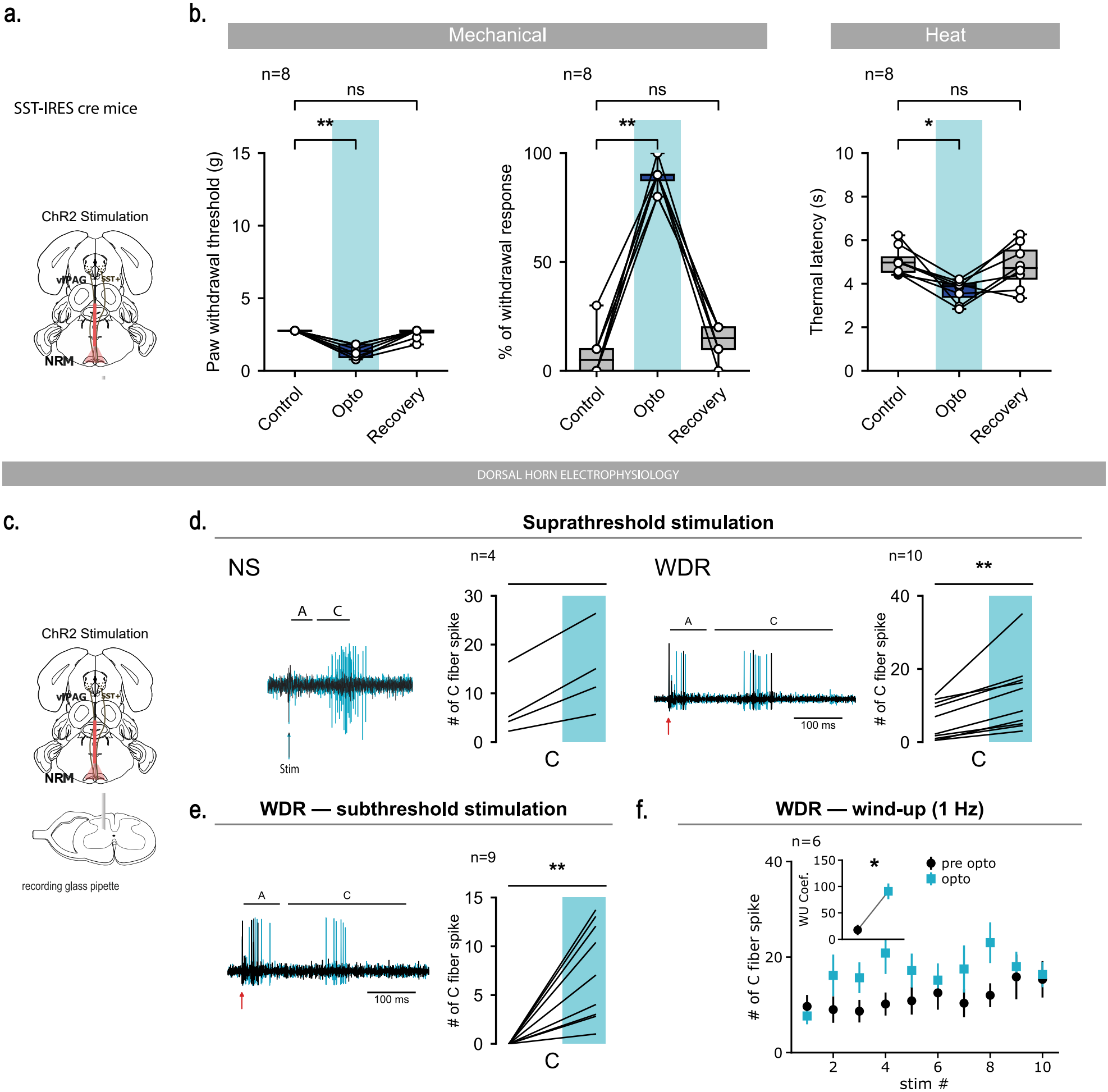
Activation of SST^vlPAG^ + terminals in the NRM facilitates mechanical and thermal nociception and dorsal horn neuron responses. **a.** Viral strategy in SST-IRES-Cre mice (AAV-EF1a-DIO-hChR2(H134R)-EYFP-WPRE-pA in the vlPAG) and optical stimulation of SST+ terminals in the NRM. b. Von Frey paw withdrawal thresholds (SUDO method, left), percentage of withdrawal responses to repeated application of a 2 g filament (5 trials, middle; a single filament could be used because all eight mice had the same baseline threshold of 2.76 g, so 2 g was subthreshold for every animal) and thermal withdrawal latency (plantar test, right) in ChR2 mice with the light OFF (Control), ON (Opto, 2 Hz, 5 ms) and OFF (Recovery); n = 8 mice. Friedman test followed by Dunn’s multiple comparison test. c. Schematic of the optical stimulation of SST+ vlPAG terminals in the NRM and of the extracellular recording site in the spinal dorsal horn. d. Suprathreshold electrical stimulation. Left: raw traces of a control (black) and ChR2 activation (blue) response in a nociceptive-specific (NS) and a WDR neuron. Right: C-fibre spike counts during light OFF and ON (NS, 4 neurons from 3 mice; WDR, 10 neurons from 3 mice). e. Subthreshold electrical stimulation of WDR neurons: raw trace (left) and C-fibre spike counts during light OFF and ON (right; 9 neurons from 3 mice). f. C-fibre spike count of WDR neurons during 1 Hz repetitive stimulation (wind-up) before (pre opto) and during (opto) ChR2 activation of SST^vlPAG^ + terminals in the NRM (mean ± SEM, 6 neurons from 3 mice). Inset: wind-up coefficient. Wilcoxon matched-pairs signed rank tests throughout, as for the other electrophysiological measures. In d, the NS group comprises four neurons, for which a Wilcoxon test cannot reach P < 0.05 whatever the data; no significance marker is therefore shown. The C-fibre response nonetheless increased in all four neurons, from 2.25 to 5.67, from 4.25 to 11.25, from 5.25 to 15.0 and from 16.5 to 26.0 spikes. *P<0.05, **P<0.01, ***P<0.001.

### SST^vlPAG^ terminals contact spinally projecting 5-HT neurons of the NRM

We next determined the connections between SST^vlPAG^ and neurons in the NRM. We first performed immunohistochemistry with SST and TPH2 antibodies. Although we did not observe SST-positive cell bodies in the NRM, we identified clear SST-positive fibres and putative boutons, some of which contacting TPH2-positive cell bodies and fibres (Fig. 4a).

**Figure 4:**
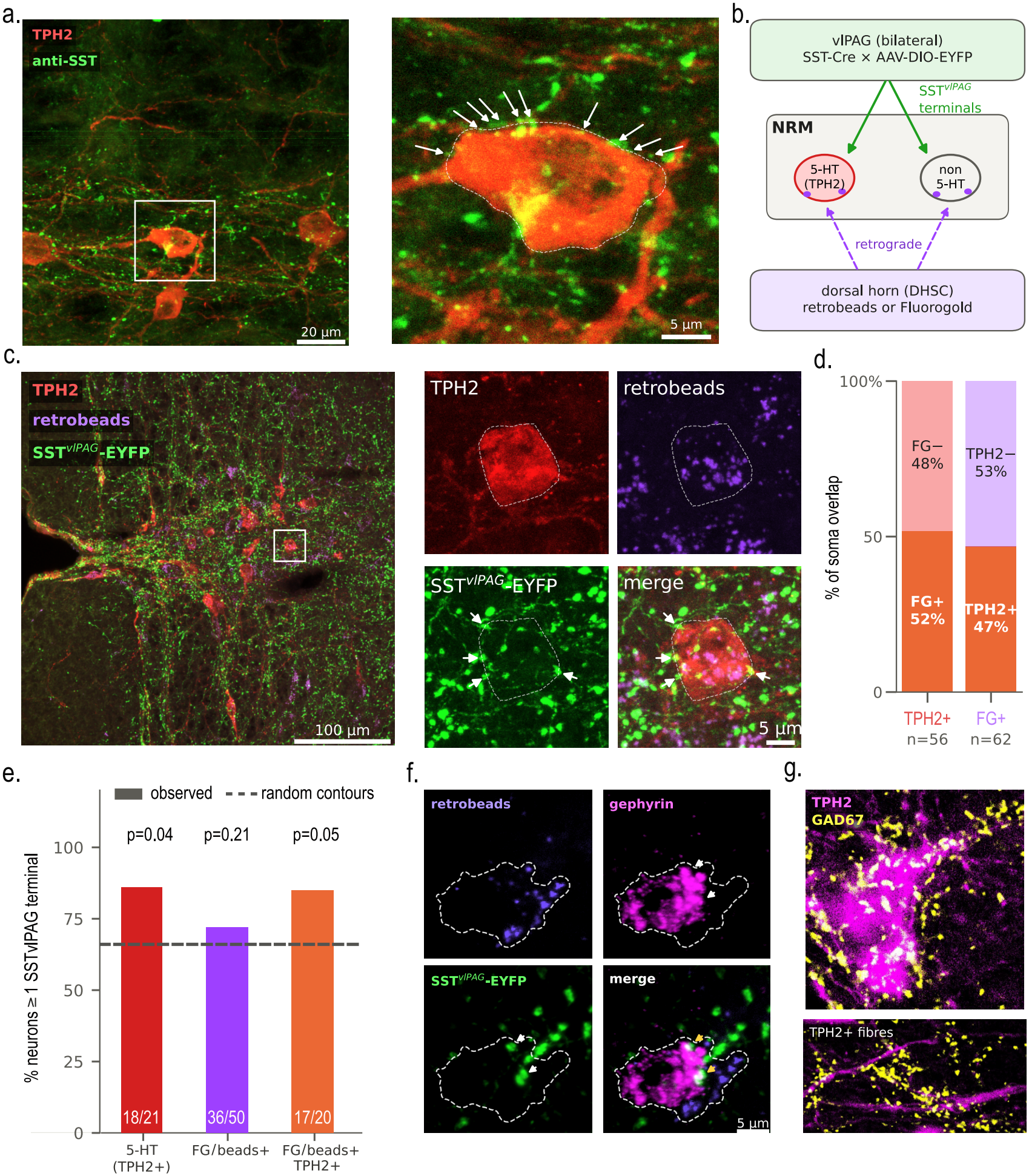
SST^vlPAG^ terminals contact spinally projecting 5-HT neurons of the NRM. a. Immunostaining for SST and TPH2 in the NRM. SST-positive fibres and putative boutons are apposed to TPH2-positive somata and fibres. Scale bars 20 µm and 5 µm (inset). b. Strategy: a Cre-dependent AAV encoding synaptophysin-GFP was injected bilaterally into the vlPAG of SST-Cre mice, and retrobeads or Fluoro-Gold were injected into the dorsal horn of the spinal cord to label spinally projecting NRM neurons. Sections were immunostained for TPH2. c. Confocal images of the NRM showing TPH2 (red), retrogradely labelled neurons (violet) and SST^vlPAG^ -EYFP terminals (green), and the merge; scale bars 100 µm and 5 µm. d. Overlap between the two populations: 52% of TPH2-positive neurons were retrogradely labelled (29/56) and 47% of retrogradely labelled neurons were TPH2-positive (29/62); 89 distinct neurons counted in 3 mice (Fluoro-Gold dataset). e. Percentage of neurons receiving at least one SST^vlPAG^ varicosity, observed versus randomly placed outlines of the same shape: 5-HT neurons (TPH2-positive) 18/21, spinally projecting neurons 36/50, double-labelled neurons 17/20; 3 mice for the Fluoro-Gold dataset and 1 mouse for the synaptophysin dataset, the three classes overlapping. One-sided binomial test against the random distribution. The chance level was computed separately for each class and differed by less than two percentage points between them (67.1% for TPH2-positive and 65.4% for TPH2-negative neurons in the dataset in which both could be measured), so a single common level of 66% is shown. f. SST^vlPAG^ varicosity apposed to the membrane of a spinally projecting NRM neuron and facing a gephyrin punctum; retrobeads, gephyrin, SST^vlPAG^ -EYFP and merge. g. GAD67 and TPH2 immunostaining showing GABAergic terminals apposed to TPH2-positive somata and fibres; scale bar 5 µm. See also Figure S4. Panels a, b, f and g are illustrative and were not quantified.

To determine whether these terminals arise from the vlPAG, we injected a Cre-dependent AAV encoding synaptophysin-GFP bilaterally into the vlPAG of SST-Cre mice, and red retrobeads into the dorsal horn of the spinal cord (DHSC) to label NRM neurons projecting to the spinal cord (Fig. 4b). Sections were then immunostained for TPH2 to identify 5-HT neurons. We observed SST^vlPAG^ terminals (green) throughout the NRM, intermingled with retrogradely labelled (violet) and TPH2-positive (red) neurons, and identified spinally projecting 5-HT neurons receiving SSTvlPAG terminals (Fig. 4c). To determine the proportion of spinally projecting 5-HT neurons we spinally injected Fluoro-Gold into the lumbar spinal cord of SST-cre mice. 5-HT projecting neurons form a large population: 52% of TPH2+ NRM neurons (29/56) were retrogradely labelled from the DHSC, and 47% of Fluoro-Gold-labelled neurons (29/62) were TPH2+ (Fig. 4d).

We quantified SST^vlPAG^ varicosities apposed to manually outlined somata and found that overall, 86% of 5-HT NRM neurons (18/21), 72% of retrogradely labelled neurons (36/50) and 85% of double-labelled neurons (17/20) received at least one SST^vlPAG^ terminal (Fig. 4e). Because SST^vlPAG^ fibres are dense in the NRM, we compared these values with randomly placed outlines of the same shape (66%). Contacts exceeded chance on 5-HT neurons (p = 0.04) and on double-labelled neurons (p = 0.05), but not on the total of spinally projecting neurons (p = 0.21).

Gephyrin is the scaffolding protein that anchors GABAA and glycine receptors at inhibitory postsynaptic densities, so its apposition to a presynaptic varicosity marks an inhibitory synapse. Using gephyrin immunostaining, we found that SST^vlPAG^ varicosities apposed to the membrane of spinally projecting NRM neurons faced a gephyrin punctum (Fig. 4f). This suggests that some SST^vlPAG^ contacts onto NRM projection neurons are inhibitory.

To confirm that 5-HT neurons receive GABA inhibition, we also performed GAD65-67 immunostaining to identify GABAergic terminals and observed contacts on TPH2-positive neurons (Fig. 4g, S4). GAD67 puncta were about twice as dense around somata as expected by chance on spinally projecting 5-HT neurons (p = 0.004) and on projecting non-5-HT neurons (p = 0.004), but not on non-projecting 5-HT neurons (p = 0.07). However, the three classes did not differ from one another (Kruskal-Wallis p = 0.74; Fig. S4e).

Together, these results suggest that SST^vlPAG^ neurons make inhibitory contacts onto NRM neurons, including spinally projecting 5-HT neurons, and that local GABAergic terminals of the NRM broadly innervate 5-HT neurons, whether or not these project to the spinal cord. SST^vlPAG^ neurons could therefore inhibit 5-HT^NRM^ neurons projecting to the spinal cord directly or indirectly.

### Blockade of GABA_A_ in the NRM suppressed the SST^vlPAG^ induced facilitation of C-fibre inputs of DHSC neurons

To test whether an inhibitory component explains the functional nature of the SST^vlPAG^ to NRM relay, we performed single-unit extracellular recordings and to determine the presence of inhibitory neurons we used a cannula to inject the GABA_A_/Gly blocker picrotoxin in the NRM. Pharmacological blockade of GABAA/Gly receptors in the NRM significantly reduced SST^vlPAG^ facilitation (175.6 ± 13.2% of the pre-stimulation response after saline versus 40.3 ± 26.0% after picrotoxin, 8 neurons in each group, Mann-Whitney P = 0.0095; Fig. 5a–c). Moreover, WDR response to peripheral stimulation is inhibited by SST^vlPAG^ activation after picrotoxin (Wilcoxon P = 0.023), and increased after saline (P = 0.0078; Figure S5). These results show that SST^vlPAG^ facilitate spinal nociceptive transmission through a NRM inhibitory component.

**Figure 5:**
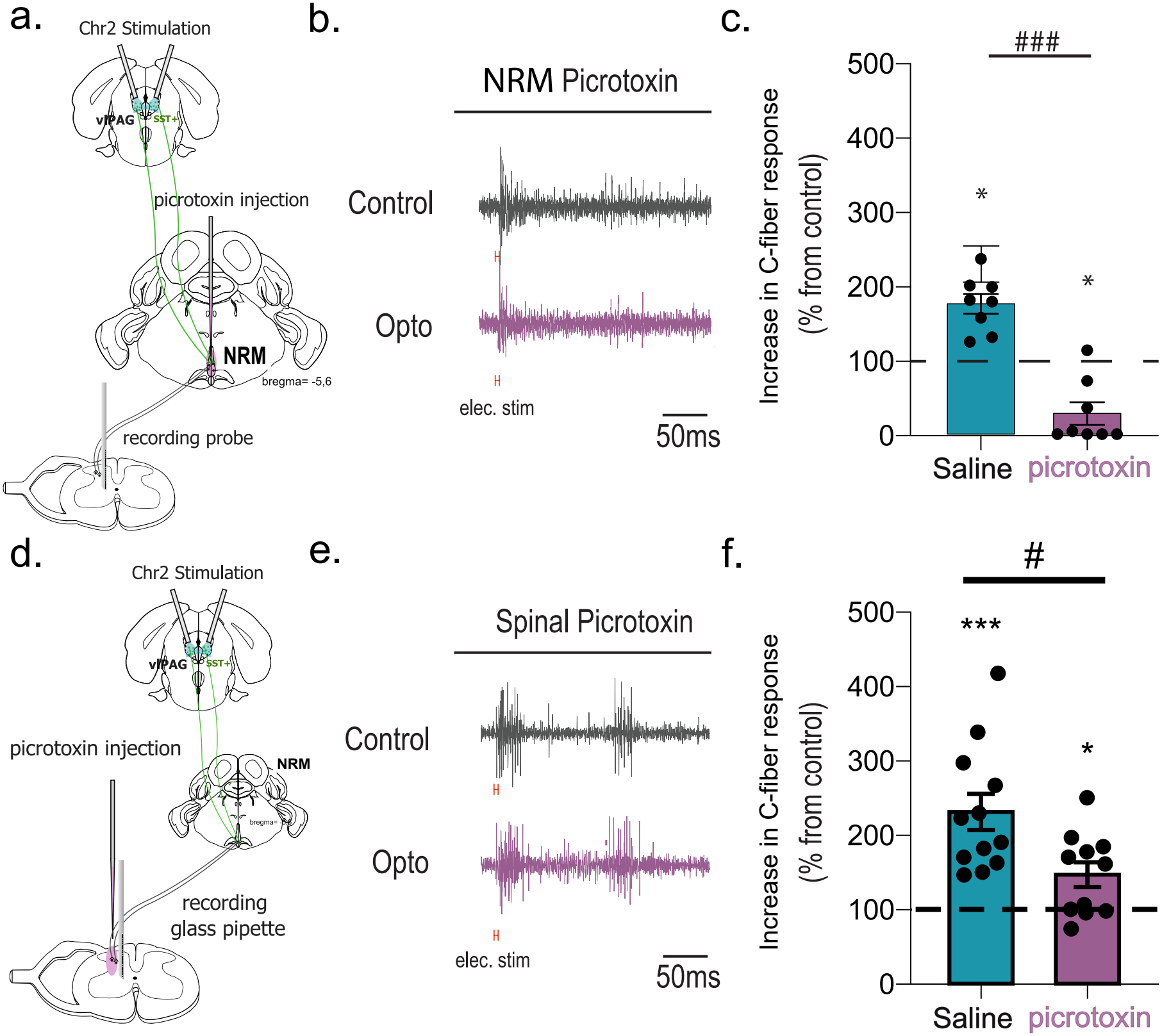
WDR recordings in anaesthetized mice during GABAergic blockade in the NRM or in the DHSC combined with SST^vlPAG^ activation. a. Schematic of the SST-IRES-Cre mouse line with a coronal section of the vlPAG, the optical and pharmacological strategy, and the electrophysiological recording site in the DHSC. b. Raw traces of a control (grey) and of SST+ cell activation (purple) for a suprathreshold electrical stimulation of a WDR neuron during picrotoxin injection in the NRM. c. C-fibre count, expressed as percentage of change during opto, for saline and picrotoxin injections in the NRM; the raw traces, the peri-stimulus time histograms and the absolute spike counts of the same neurons are shown in Figure S5. d. Schematic of the SST-IRES-Cre mouse line with a coronal section of the vlPAG, the optical and pharmacological strategy, and the recording site in the DHSC. e. Raw traces of a control (grey) and of SST+ cell activation (purple) for a suprathreshold electrical stimulation of a WDR neuron during picrotoxin application onto the DHSC. f. C-fibre count, expressed as percentage of change during opto, for saline and picrotoxin in the DHSC; the corresponding absolute spike counts are shown in Figure S7. c, 8 neurons from 3 mice; f, 12 neurons after saline and 11 after picrotoxin, from 3 mice; only wide-dynamic-range neurons were included in f. Light effect: Wilcoxon signed rank test against 100%. Drug effect: Wilcoxon matched-pairs signed rank test in c, where the same neurons were recorded before and after picrotoxin. In f the two groups were compared by an analysis of covariance on log-transformed spike counts with the pre-stimulation response as covariate, picrotoxin reducing the facilitation to 0.65 of its saline value (95% CI 0.48-0.89, P = 0.014) with 5 ms light pulses and to 0.35 (0.22-0.56, P = 0.0006) with 50 ms pulses. *P<0.05, **P<0.01, ***P<0.001 (light effect); #P<0.05, ##P<0.01, ###P<0.001 (drug effect).

### Blockade of GABA_A_ in the spinal cord reduced the SST^vlPAG^ induced facilitation of C-fibre inputs of DHSC neurons

We previously demonstrated that 5-HT descending pathways control nociceptive transmission through activation of 5-HT receptors in inhibitory interneurons in the DHSC^19,21^. As we show putative synapses between SST^vlPAG^ terminals and 5-HT neurons projecting to the spinal cord, we wondered whether a spinal blockade of GABA_A_ receptors in the DHSC could also alter the SST^vlPAG^ facilitation of C-fibre inputs. Therefore, we perfused picrotoxin above the spinal cord while recording DHSC neuron response to peripheral stimulations. Picrotoxin raised baseline C-fibre responses about twofold (Figure S6). Because the facilitation is expressed relative to that baseline, the two conditions were compared with an analysis of covariance on log-transformed spike counts, taking the pre-stimulation response as covariate. On that basis, picrotoxin reduced the SST^vlPAG^ facilitation to 0.65 of its saline value (95% CI 0.48-0.89, P = 0.014) with 5 ms light pulses and to 0.35 (0.22-0.56, P = 0.0006) with 50 ms pulses (Fig. 5d-f); the underlying spike counts are shown in Figure S7. The facilitation nonetheless remained significant under picrotoxin (P = 0.027 and P = 0.031). These results suggest that SST^vlPAG^ activation facilitates C-fibre inputs at least in part through spinal inhibitory interneurons.

### SST^vlPAG^ and 5-HT^NRM^ optogenetic activation play parallel and opposite actions in spinal nociceptive control

As we showed that, 1) spinal inhibitory interneurons are involved in SST^vlPAG^ descending facilitation, 2) there are putative synaptic contacts between SST^vlPAG^ and 5-HT^NRM^ and 3) GABA_A_ in the NRM mediates SST^vlPAG^ facilitation, we hypothesized that SST^vlPAG^ and 5-HT^NRM^ are part of the same descending network, SST^vlPAG^ neurons inhibiting the 5-HT^NRM^ neurons that themselves exert a tonic inhibitory control over spinal transmission through local inhibitory interneurons. To investigate this connection, we performed two complementary experiments using two different transgenic mouse lines (Fig. 6). In 5-HT-Cre mice, a Cre-dependent viral vector encoding ChR2 was injected into the NRM to selectively express ChR2 in 5-HT neurons. In SST-Cre mice, the same viral vector was injected into the vlPAG to selectively target SST-expressing neurons. We then performed optogenetic excitation of either SST^vlPAG^ or 5-HT^NRM^ neurons. After saline *ip* injection, **e**xcitation of the SST^vlPAG^, induced a significant decrease in mechanical threshold while excitation of the 5-HT^NRM^ induced the opposite. Interestingly, furosemide, a blocker of chloride transporters, induced mechanical allodynia in both groups of mice. In this condition, optogenetic excitation of 5-HT^NRM^ produced a significant decrease in mechanical threshold while the excitation of SST^vlPAG^ induced a significant increase in mechanical threshold (Fig. 6b). These results show that disruption of the chloride balance reverses the effects of the two descending pathways in opposite directions, suggesting they act together. Finally, spinal modulation of inhibitory balance modifies how descending neural circuits control nociceptive transmission.

**Figure 6:**
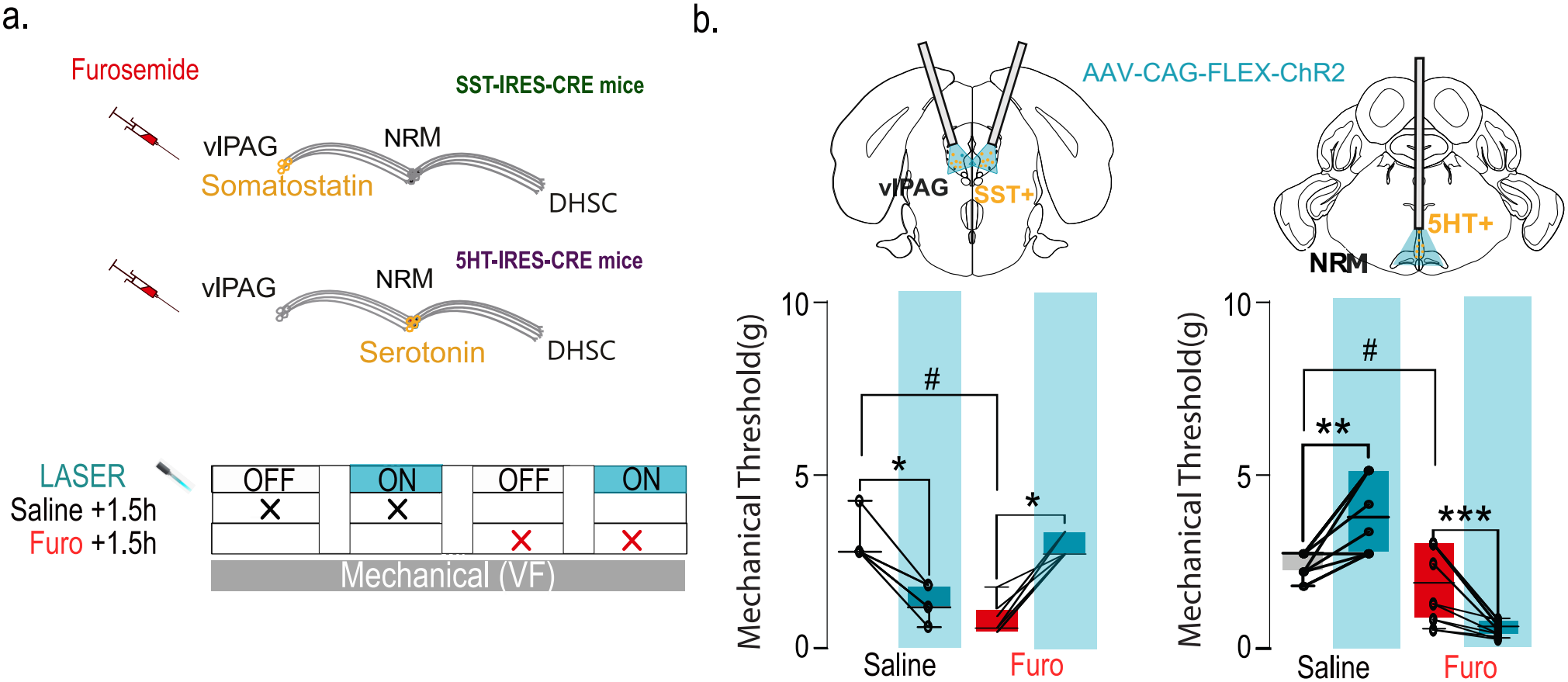
SST^vlPAG^ and 5-HT^NRM^ activation exert opposite actions once spinal chloride homeostasis is disrupted. **a.** Schematic of the pharmacological strategy in the somatostatin and serotonin Cre mouse lines (top) and of the optogenetic and pharmacological protocol (bottom). **b.** Top: schematic of the vlPAG (left) and NRM (right) coronal sections with the position of the stimulating fibre. Bottom: paw withdrawal threshold in the Von Frey test, before and during (blue) optical stimulation, 1.5 h after intraperitoneal injection of saline or furosemide, in the SST-ChR2 group (n = 7, left) and the 5-HT-ChR2 group (n = 12, right). Two-way repeated-measures ANOVA within each group: drug by light interaction F(1,6) = 103.1, P = 5.3 × 10⁻⁵ in the SST-ChR2 group and F(1,11) = 26.0, P = 3.4 × 10⁻⁴ in the 5-HT-ChR2 group; both remain significant on the log scale on which the SUDO algorithm operates (P = 3.3 × 10⁻⁴ and P = 4.3 × 10⁻⁶), which excludes a floor effect as the sole explanation. The two groups are separate cohorts and were not compared statistically. Light effect: *P<0.05, **P<0.01, ***P<0.001. Drug effect: #P<0.05, ##P<0.01, ###P<0.001.

## Discussion

Overall, our results demonstrate a new descending pathway whose polarity is determined at its spinal end rather than at its origin. SST^vlPAG^ project directly to the nucleus raphe magnus (NRM), where they contact identified 5-HT^NRM^ neurons that themselves project to the DHSC (Fig. 4). This projection is mainly inhibitory and GABA_A_-dependent (Fig. 4e, Fig. 5). *In vivo*, bidirectional manipulation of SST^vlPAG^ neurons changes the evoked responses of both NS and WDR dorsal horn neurons, selectively for nociceptive (A-delta and C) fibre-evoked activity and for wind-up (Fig. 2, Fig. 3). Critically, the direction of that change is not fixed as blocking spinal chloride extrusion with furosemide inverts it (Fig. 6). These results show that SST^vlPAG^ does not encode analgesia or hyperalgesia as such but rather sets the gain of a serotonergic relay whose valence is read out by the chloride gradient of the spinal neurons (See scheme, Fig. S8).

### A molecularly defined relay between forebrain command and serotonergic output

It is now well established that this descending serotonergic control originates in the forebrain. Tan and colleagues^23,24^ demonstrated that cortical structures engage bulbospinal serotonergic pathways and modulate spinal nociceptive processing, and Huang et al.^25^ showed that amygdalar output does the same. These studies have shown that the descending serotonergic pathway is not merely a background tone, but a state-dependent system that can be recruited and is under the control of the forebrain, marking a turning point in our current understanding of the entire descending axis. Forebrain command mostly did not reach the dorsal horn directly; it must pass through a relay onto the serotonergic cells that actually project there. The vlPAG was the obvious candidate, but it was defined as a region rather than as a cell type, and the PAG is cytoarchitecturally and neurochemically heterogeneous. Our results show that the presynaptic element is an SST-defined vlPAG population connected to a postsynaptic element that is a 5-HT^NRM^, projecting to the spinal cord and the transmission is GABA_A_-dependent. Placing our results in the existing architecture of the fear–analgesia axis produces a circuit with an unusual but explanatory structure. Tovote et al.^26^ showed that GABAergic input from the central amygdala (CeA) disinhibits vlPAG output neurons. We previously showed that inhibition of SST^vlPAG^ neurons is analgesic, and that this population is approximately 65% GABAergic^16^. We show here that SST^vlPAG^ neurons inhibit the serotonergic output of the NRM. Chained together, these three observations describe a pathway containing two sign inversions in series: the CeA inhibits SST^vlPAG^ neurons, which disinhibits 5-HT^NRM^ neurons, which engages inhibitory control in the dorsal horn. Net analgesia is produced not by a single excitatory command but by the removal of a brake on a brake. This resolves two observations that are otherwise difficult to reconcile. It explains why inhibiting SST^vlPAG^ neurons is analgesic rather than hyperalgesic, and it explains our own finding that activating SST^vlPAG^ neurons abolishes fear-conditioned analgesia^16^. On this account, fear-conditioned analgesia is not a separate analgesic system but a transient release of an inhibitory gate that is tonically engaged.

### Spinal locus: C-fibre selectivity, wind-up, and the chloride dependence

Both NS and WDR neurons were affected, but the effect was restricted to nociceptive fibre-evoked responses and to wind-up: A-delta- and C-fibre-evoked responses were facilitated whereas the A-beta-evoked response was spared (Fig. 2, Fig. 3f). Two features of that profile are worth separating. Selectivity for a class of afferent input points to a locus upstream of the recorded neuron, where nociceptive input can be acted on independently of A-beta input, rather than to a change in the intrinsic postsynaptic gain of the dorsal horn neuron, which would be expected to affect all converging inputs. This inference is strengthened by the subthreshold condition, in which A-fibres are necessarily recruited, since their electrical threshold is lower than that of C fibres, yet only the C-fibre response emerges. Selectivity for wind-up points to an action on temporal summation, which is NMDA-receptor-dependent and highly sensitive to the amount of transmitter released per stimulus. Two mechanisms can account for an input-selective locus. The first is primary afferent depolarization (PAD): spinal GABAergic interneurons acting through GABA_A_ receptors on primary afferent terminals produce presynaptic inhibition, and PAD is chloride-dependent — the same variable that furosemide manipulates^8,27^. The second is facilitation of an excitatory interneuron interposed in the polysynaptic nociceptive pathway, which would produce the same input selectivity without any action on the afferent terminal itself; the requirement that the illumination precede the afferent volley and the attenuation produced by spinal picrotoxin are consistent with such a relay. Our data do not discriminate between the two, and we note that they are not mutually exclusive.

### Chloride balance and SST^vlPAG^ to 5-HT^NRM^ descending control

We show that blocking chloride transporters can switch the effect of SST^vlPAG^ manipulation. Together with neuro-anatomical data and the involvement of GABA_A_ and 5-HT^NRM^, this result suggests that spinal loss of inhibition or disinhibition mechanisms are responsible for the sign of the descending pain control independently of the nature of the projecting pathways. This is in accordance with our previous results showing 5-HT switch promoted by chloride imbalance in a model of neuropathic pain^21^. It also raises the question of the nature of the SST^vlPAG^ descending pathway in a context of neuropathic pain, that could be changed into descending analgesia. This could have important consequences on the control of nociception by fear and stress in pain pathology. Indeed, we have recently shown in naive animals that fear conditioned analgesia is blocked by optogenetic manipulation of SST^vlPAG, 16^ suggesting that fear promotes SST^vlPAG^ inhibition and analgesia. Our results suggest that in neuropathic pain, such fear-induced inhibition of SST^vlPAG^ could have the opposite consequences i.e., an increased nociception. This could be one mechanism explaining fear/stress induced hyperalgesia with stress worsening pain^3^. However, furosemide is not KCC2-selective, as it blocks NKCC1 with comparable potency. The two transporters move chloride in opposite directions and are differentially distributed: dorsal horn neurons rely on KCC2 to maintain a low intracellular chloride concentration, whereas primary afferent terminals rely on NKCC1 to maintain a high one. Furosemide therefore shifts the chloride gradient in opposite directions at the two sites. The functional consequences, however, converge. Because GABA_A_ activation is hyperpolarizing in dorsal horn neurons and depolarizing at afferent terminals, loss of KCC2 function weakens postsynaptic inhibition and loss of NKCC1 function weakens PAD-mediated presynaptic inhibition. Both reduce net GABAergic control of nociceptive transmission. This convergence is why our results are robust evidence that the polarity of descending control is set by spinal chloride homeostasis. Furosemide was given systemically here, so it also reached supraspinal sites; an intrathecal administration would restrict the manipulation to the spinal cord and is the obvious next step to localize the effect. Furosemide was also given systemically, and as a loop diuretic it has substantial peripheral actions, so a peripheral contribution to the inversion cannot be excluded; intrathecal delivery or a KCC2-selective compound would be required to attribute it to spinal chloride alone. However, we have already shown that 5-HT descending pathways can be switched to facilitation by blocking specifically KCC2 with VU0463271^28^ in naive mice^21^ and boosting KCC2 switched facilitation into inhibition in neuropathic pain. It strongly suggests the involvement of KCC2 here in the spinal nociceptive control mediated by SST^vlPAG^. This bidirectional pharmacology rests on the chloride-extrusion-enhancer strategy established by Gagnon et al.^29^ and on the demonstration by Lavertu et al.^30^ that enhancing K–Cl cotransport restores normal spinothalamic sensory coding in a neuropathic pain model.

### Sex as a biological variable

All experiments reported here were performed in male mice, and the circuit we describe is one in which sex is known to matter at both ends. In the midbrain, Loyd and Murphy showed that the anatomical organization of the PAG–NRM pathway and its recruitment during persistent inflammatory pain are sexually dimorphic in the rat, that µ-opioid receptor expression in the PAG differs between sexes, and that lesioning µ-opioid receptor-expressing vlPAG neurons attenuates morphine analgesia in males but not in females^31,32^. In the spinal cord, Sorge and colleagues established that mechanical pain hypersensitivity is mediated by microglia in males and by adaptive immune cells in females, so that male mice cannot be treated as proxies for females^33^. A descending pathway running from the vlPAG to the dorsal horn therefore crosses two levels at which sex differences have already been documented.

It is not that the entire pathway operates identically in females, but that the sign of the effect, facilitation or inhibition, is set by one specific variable, the chloride gradient of the target dorsal horn neurons, and that this gradient is not itself sexually dimorphic. Mapplebeck et al. showed that blocking KCC2 in uninjured animals reproduces the behavioural and electrophysiological features of neuropathic pain in both sexes, that nerve injury downregulates KCC2 to the same extent in both, and that counteracting chloride dysregulation reverses those changes in both^34^. Our own work on the serotonergic arm of this circuit was carried out in both sexes and analysed by sex, and no sex difference was detected in either study^19,21^, whereas the facilitatory role of vlPAG SST neurons reported by Zhang and colleagues was, like ours, established in males alone^17^. We therefore consider it plausible that the SST^vlPAG^ → 5-HT^NRM^ relay operates in the same way in females, since the step that determines the polarity of its spinal effect is common to both sexes. Testing it directly, with oestrous-cycle monitoring and enough power to detect an interaction rather than a main effect, is the first extension of this work.

### SST^vlPAG^ involved in opioid disinhibition?

The classical disinhibition model of opioid analgesia holds that morphine acts within the vlPAG by suppressing GABAergic transmission onto output neurons, thereby releasing descending control^35^. µ-opioid receptor activation inhibits a large subset of vlPAG neurons, but the identity of the GABAergic population concerned has never been settled. SST^vlPAG^ neurons are a strong candidate. They form a large GABAergic population of the vlPAG, approximately 95% of GABA neurons^16^; they project long-range to the NRM; and their inhibition is analgesic whereas their activation suppresses endogenous analgesia. Finally, if the sign of descending control is set by spinal chloride homeostasis, then any treatment acting through this pathway, opioids included, should lose efficacy under the conditions in which KCC2 function is compromised. That is the situation in neuropathic pain, where KCC2 downregulation in the dorsal horn is well documented^9,10,30^ and where disrupting neuronal chloride homeostasis is sufficient to turn morphine analgesia into hyperalgesia^36^. This may contribute to the modest effect sizes of opioids in neuropathic pain, which have led to their recommendation only as second- or third-line treatments^37^.

### Translational implications

The practical consequence of these findings is a shift in where therapeutic effort should be directed. If the valence of the descending control in nociception is set spinally rather than supraspinally, then a pathway that produces analgesia in a healthy nervous system can produce facilitation in one where chloride homeostasis has failed, without any change in the descending command itself. The paradoxical coexistence of descending facilitation and descending inhibition, long debated in the field, does not reflect two anatomically distinct systems; it may reflect one system read out by a spinal variable that changes with pathology. This reframes two clinical observations. First, it offers a mechanism for why descending-modulation-targeted interventions show inconsistent efficacy across pain conditions: the same intervention should help where KCC2 function is intact and fails, or worsen matters, where it is not. Second, it suggests that KCC2 status is a candidate stratification variable rather than merely a therapeutic target, as it is a way of predicting who will respond to a given centrally acting analgesic, and not only a lesion to be repaired. Restoring spinal chloride extrusion, with KCC2 enhancers of the CLP290 class or related approaches^29^, would not be analgesic in itself in this framework; it would restore the conditions under which descending inhibition and opioid pharmacology can work as intended. Testing whether KCC2 restoration recovers the analgesic efficacy of this pathway in neuropathic models is, in our view, the most direct translational test of the mechanism described here.

## Material and methods

### Surgeries

#### Animal

We used either male heterozygous, homozygous Sst-IRES-Cre (Jackson Laboratory), homozygous ePET-cre (5-HT-cre) and ePET::Ai9tdtomato mice age 8-14 weeks, that were individually housed under a 12 h light-dark cycle and provided with food and water ad libitum. All procedures were performed in accordance with standard ethical guidelines (European Communities Directive 86/60-EEC) and were approved by the committee on Animal Health and Care of Institut National de la Santé et de la Recherche Médicale and the French Ministry of Agriculture and Forestry (agreement #A3312001), approval numbers APAFIS#25605, APAFIS#32137, APAFIS#26108; APAFIS#21068).

#### Viral injections and optogenetics

For optogenetics manipulation of SST+ neurons of the vlPAG in the descending modulation of the nociceptive transmission, 8- to 10-week-old Ires-SST-Cre male mice were deeply anesthetized under 4% isoflurane in an induction chamber, then moved, and maintained under 1.5% isoflurane. Eyes were protected with ocular gel (Ocry-gel, Lab TVM, France), 100 µl (0.3 µg/ml) of buprenorphine was intraperitoneally injected (and repeated 6 hours after the surgery), and 20 µl of lidocaine 1% was administered locally (scalp) to alleviate pain during surgery. Mice were placed on a stereotaxic frame (RWD Desktop Digital Stereotaxic Instruments, Shenzhen, China), the head was fixed with ear bars and a feedback-controlled heating pad (World Precision Instrument, Sarasota, USA), which ensured maintenance of core body temperature at 37°C. The skin was shaved and cleaned with saline and betadine before cut open, and the surface of the skull was cleaned to expose the Bregma and Lambda. To specifically target the vlPAG, we used from bregma, at −4.4 AP/±1.5 ML/−2.45 DV from dura (antero-posterior/medio-lateral/dorso-ventral, respectively), with the capillary tilted 20° from the vertical, which places the injection across the lateral and ventrolateral columns of the PAG, as described previously^16^, and a small hole (1-mm diameter) was drilled to expose the surface of the brain (RWD Microdrill, Shenzhen, China). Pulled borosilicate glass capillaries (Ringcaps, DURAN, Hirschmann Laborgeräte, Germany) were used to microinject a total of 150-200 nl of selected viruses bilaterally with a speed of injection of 50nl/min. We used AAV-EF1a-DIOhChR2(H134R)-EYFP-WPRE-pA (4.5 × 10^12^ vg/ml UNC Vector Core) for light activation, ArchT (AAV9-CAG-FLEX-ArchT-GFP 4.7×10^12^ vg/ml) UNC Vector Core or AAV-CAG-Flex-GFP (4.8 × 10^12^ vg/ml, UNC Vector Core) as control. For anatomical tracing we used AAV-FLEX-synaptophysin-GFP (Addgene #137188) to label presynaptic terminals in the NRM. To specifically target the NRM, we used the same reference and, at −5.8 AP/0.0 ML/−5.2 DV from dura, we injected an AAV-EF1a-DIOhChR2(H134R)-EYFP-WPRE-pA (4.5 × 10^12^ vg/ml UNC Vector Core). For retrograde labelling of spinally projecting NRM neurons, Fluoro-Gold (1% in saline, 100 nl) was injected into the dorsal horn of the lumbar spinal cord under isoflurane anaesthesia (1.5%), through the same surgical approach as for the electrophysiological recordings. Animals were perfused one week after the injection. In the second retrograde-labelling dataset, red retrobeads were used instead of Fluoro-Gold and were injected undiluted, 100 nl into the dorsal horn of the lumbar spinal cord, through the same surgical approach and with the same one-week survival. Glass capillaries were kept in the injection site 5 min after injection and then retracted slowly over 3 min. The surgical sites were sutured and cleaned with diluted betadine (1/10) and treated with 1% lidocaine. Animals were kept on a heating pad and monitored until fully recovered (30 min) before being returned to their cage after the procedure.

### Optical fibre implantation

Optical cannulas including ceramic ferrule (AMS Technologies, Germany) in combination with a multimode optical fibre (Ø200µm, Thorlabs, NJ, USA) were implanted either bilaterally in the vlPAG at −4.4 AP/±1.0 ML/−1.8 DV from dura, with the cannula tilted 10° from the vertical, or above the NRM at −5.8 AP/0.0 ML/−5.2 DV from dura. Before the cannula implantation, the optical fibres were prepared and cleaved to the appropriate length (3mm for the vlPAG, 5.5 mm for the NRM), and the light intensity emitted through the fibres was assessed using a power meter (PM-100D, Thorlabs, NJ, USA) and set to 10 mW. For NRM implantation, the skin was opened to expose the skull, and the surface was cleaned to expose the Bregma and Lambda. A small hole was drilled to expose the surface of the brain. With the help of a stereotaxic cannula holder (Thorlabs, NJ, USA), the optical cannula was lowered into the hole, and dental cement was used to secure it in place. Once the cement was dry, it was covered with black nail polish to reduce the risk of external illumination.

### Behavioral pain assessment

Behavioral experiments were carried out blind and performed following procedures previously described^21^. For optogenetic experiments, the experimenter did not know the virus (ChR2, ArchT or GFP) injected into the tested mice.

#### Paw withdrawal threshold

The behavioural cohorts were run as several successive batches. Every mouse was tested for its mechanical threshold, whereas the repeated-application and plantar tests were performed on a subset of the batches only; this is the reason for the unequal group sizes across the panels of Figure 1. No animal was excluded from a test it had undergone. Animals were placed in a square plastic frame with a mesh grid on the floor. After 10 min of habituation, animals were tested for mechanical threshold using Von Frey Hairs (Bioseb, France). Five successive tests were performed by applying a Von Frey Hair on the plantar surface of the paw in mice remaining on their four paws. We assessed the mechanical threshold using the simplified up and down (SUDO) technique^38^. Briefly, starting from the 10th filament (2 g), the response of the animal to the stimulation (withdrawal or not) decided the value of the next filament. The lower filament tested whether the animal withdrew the paw, and the upper filament tested the other case. Five successive filaments were applied. Each test was separated by around 30 s. A series of SUDO was performed before, during, and after optogenetic stimulation of the SST neurons of the NRM. Paw Withdrawal Threshold (PWT) was evaluated using the last filament value +/−0.5 depending on the value of the fourth filament. To determine the value in grams, the algorithm PWT = 10(x*F+B) was used. F is the filament number obtained using SUDO, and x and B were determined from a linear regression of the logarithm of the empirically measured filament bending force plotted against the filament number [the following equation was used: log (bending force) = x * filament number + B, with x = 0.182 and B = −1.47 when 7 < F < 14, and x = 0.240 and B = −2 when 2 < F < 9)^38^.

#### Repetitive stimulations

To assess for analgesic effect, after determining the PWT, a suprathreshold filament was selected, and five repetitive applications were performed before, during, and after optogenetic stimulation of the SST+ neurons. The number of paw withdrawals was plotted as a percentage of the total number of applications (i.e., five), averaged over the two hind paws; the measure therefore varies in steps of 10%. To test for hyperalgesia effects, the same procedure was applied but with the choice of a subthreshold filament. The filament was selected individually for each animal in the vlPAG cohorts, whose baseline thresholds were widely distributed (1.47 to 9.71 g). In the cohort used for the stimulation of SSTvlPAG terminals in the NRM, every animal had the same baseline threshold (2.76 g in all eight mice), so a single 2 g filament was subthreshold for all of them and was used throughout; the choice is therefore equivalent to the individual selection made in the other cohorts.

#### Thermal latency

Animals were placed in a Plexiglas cage with a transparent glass floor. An infrared laser beam of calibrated value was applied on the plantar surface of the paw until the animal withdrew its paw. The value of the latency was measured in seconds. Two trials separated by at least 2 min to avoid sensitization were performed before, during, and after optogenetic stimulation of SST+ neurons of the vlPAG. An average value of each trial was then compared between conditions. Laser intensity was adapted to the pathophysiological condition: infrared intensity (IR50) was used for naïve animals that give a mean withdraw latency around 5 to 10 s.

#### Drug injections

Furosemide (Sigma Aldrich, 20 mg/kg) was dissolved in DMSO and diluted in saline, and administered intraperitoneally one hour and thirty minutes before testing; control animals received the same volume of the matched vehicle. Picrotoxin (Tocris) was used at 100 µM throughout: 1 µl was injected into the NRM through the implanted cannula (Fig. 5a–c), and 50 µl was applied directly onto the exposed dorsal surface of the spinal cord (Fig. 5d–f, Fig. S6, Fig. S7). The latter is a superfusion, not an intrathecal injection: the solution was deposited on the preparation and left in place, without rinsing, for the whole duration of the recording. The resulting increase in excitability developed over 5 to 10 min, and recordings under picrotoxin were started once it had stabilised. The two routes are not equivalent in the dose reaching the receptors and are therefore never compared with one another. Mechanical pain assessment was then performed with and without optogenetics, as previously described in paw withdrawal threshold.

### Anatomical tracing and immunohistochemistry

For immunohistochemistry, we used the following primary antibodies: goat anti-TPH2 (1:1000; Bio-Techne), rabbit anti-GAD65/67 (1:1000; G5163, Sigma-Aldrich), chicken anti-GFP (1:1000; Aves Labs), guinea pig anti-somatostatin (1:1000; Bio-Techne) and mouse anti-gephyrin (1:500; Synaptic Systems), overnight at 4°C. After washing with 0.1 M PBS, secondary antibodies were added in 0.1 M PBS for 2 hours at room temperature. Depending on the primary antibody species and on the combination of markers imaged in the same section, we used Alexa Fluor 488–conjugated goat anti-guinea pig (1:500; Molecular Probes), Alexa Fluor 488–conjugated goat anti-rabbit (1:500; Invitrogen), Alexa Fluor 488–conjugated goat anti-chicken (1:500; Thermo Fisher Scientific), Alexa Fluor 568– or 647–conjugated donkey anti-goat (1:500; Thermo Fisher Scientific) and Alexa Fluor 568– or 647–conjugated goat anti-mouse (1:500; Invitrogen). Retrobeads and Fluoro-Gold were imaged by their native fluorescence and were never immunolabelled: Fluoro-Gold through its blue autofluorescence, the retrobeads in the 555–588 nm range. In the sections containing retrobeads, TPH2 and gephyrin were therefore revealed with the 647–conjugated secondary antibody, so that the tracer and the immunolabelling occupied separate channels; in the sections without retrobeads they were revealed with the 568–conjugated secondary. Somatostatin, GAD65/67 and GFP were revealed at 488 nm throughout.

Image acquisition. Confocal images of the NRM were acquired on a Leica SP8 with a 40x or 63x oil objective (0.095–0.12 µm/pixel; z-step 0.17–0.42 µm) or a 40x objective for gephyrin (0.047 µm/pixel, z-step 0.59 µm). Maximum-intensity projections of each stack were used for analysis; GAD immunostaining in Ai9 mice was imaged as single optical planes.

Neuron classification and outlines. Somata were outlined by hand on whole-field images displaying the TPH2 and tracer channels, and classified as retrogradely labelled (retrobeads or Fluoro-Gold) and/or TPH2-positive. Ambiguous cells, fibres and merged profiles were excluded.

Contact quantification. Images were resampled to a common pixel size (0.189 µm). Fluorescent puncta (SSTvlPAG-EYFP, GAD67) were detected as local maxima of the Gaussian-filtered image (σ = 0.8 pixel; minimum spacing 3 pixels; threshold at the 98th percentile of the field). A contact was a punctum within a ring extending 0.8 µm outside and 0.4 µm inside the soma outline. For each neuron we recorded the number of contacts and their density per 10 µm of perimeter. In Fluoro-Gold sections, puncta of the 488 channel that coincided with Fluoro-Gold granules were excluded to avoid bleed-through.

Gephyrin appositions. SST varicosities within 0.8 µm of the membrane of retrobead+ neurons were scored as apposed to gephyrin when a gephyrin punctum lay within 0.5 µm. Chance level was estimated by shifting the gephyrin map relative to the SST map (8 shifts).

Random control and statistics. For each neuron, its outline was placed at 50 random positions in the same field, keeping only placements ≥ 99% inside the image and overlapping other somata by < 5%. Observed and random values were compared with a one-sided binomial test (percentage of neurons with ≥ 1 contact), or, for densities, by normalising each neuron to the mean random density of its field and comparing the ratios with 1 using a Wilcoxon matched-pairs signed rank test. Classes were compared with Fisher’s exact, Mann-Whitney or Kruskal-Wallis tests. To pool the retrobead and Fluoro-Gold datasets, densities were normalised to each dataset’s mean random density, because background EYFP labelling differed between datasets. Analyses were run in Python (scikit-image, SciPy).

### *In vivo* electrophysiology

#### Anesthetized Single unit recordings

*In vivo* electrophysiology was performed following procedures previously described^21^. Mice were anesthetized with urethane 20% (1.5g/kg) and placed on a stereotaxic frame (M2E, Asnières, France). The vertebra of interest was identified, and then a small incision was made between the tendons and the vertebral column on either side. Vertebrae were then secured using spinal adaptor clamps, and all tissues were removed from the surface of the bone. A small hole was drilled approximately 1 mm from the midline on either the left or right side. The spinal segment (L4, L5) was exposed between vertebrae T12 and L1. Extracellular recordings of dorsal horn neurons were made with a glass pipette or Cambridge neurotech 32 channel probe (2 shanks). The signal was high-pass filtered, and neurons were selected on their response to electrical stimulation of the ipsilateral paw: WDR neurons were defined by an A-fibre response (0 to 80 ms) followed by a C-fibre response (80 to 300 ms), and NS neurons by a C-fibre response with no A-fibre component with bipolar subcutaneous stimulation electrodes. All recorded neurons displayed a C-fibre component, and none was excluded from the analysis. Windup was evaluated with 10 repetitive peripheral stimulations at 2-fold the threshold for C-fibres with a frequency of 1Hz. A windup coefficient was calculated by subtracting 10 times the number of C-spikes evoked by the first stimulation from the sum of C-spikes evoked during the 10 stimulations.

### Sample size, randomisation and allocation

No a priori power calculation was performed. Group sizes of five to ten animals were set from previous experience with these behavioural and electrophysiological measures and from the numbers covered by the ethical authorisation. Animals arrived in the experimental facility in cages of five and were processed as successive batches; each batch contained ChR2, ArchT and GFP animals, so that no experimental condition is confounded with a batch or with a housing cage, and allocation to the three groups followed this batch composition. All behavioural testing was performed blind: the experimenter did not know which opsin, or none, each animal expressed.

### Statistics

#### Behaviour

Paw mechanical threshold, percentage of withdrawal responses to repeated stimulation and thermal latency were compared before, during and after optogenetic stimulation with a Friedman test followed by Dunn’s multiple comparison test, the three conditions being measured in the same animals. A non-parametric test was used for all three measures: the percentage of withdrawal responses is bounded between 0 and 100% and varies in steps of 10%, and using the same test for every behavioural measure avoids mixing parametric and non-parametric statistics within one figure. The corresponding repeated-measures analysis of variance is reported alongside each test in the accompanying statistics file. If only two conditions were assessed, a Wilcoxon matched rank test was performed. In the furosemide experiment, the paw withdrawal threshold was measured in each mouse under both drug conditions and with the light off and on, and the drug by light interaction was tested within each group with a two-way repeated-measures ANOVA; the SST-ChR2 and 5-HT-ChR2 groups are separate cohorts and were not compared with one another.

#### Electrophysiology

Spike counts before and during optogenetic stimulation were compared using a Wilcoxon matched rank test. Windup coefficient was assessed with a Wilcoxon matched rank test. When three conditions were compared on the same neurons (control, opto and recovery), a repeated-measures one-way ANOVA followed by Dunnett’s multiple comparison test against the control condition was used. Responses expressed as a percentage of control were tested against 100%, that is against the absence of effect, with a Wilcoxon signed rank test; comparisons between saline and picrotoxin groups of unequal size were made with a Mann-Whitney test. All paired comparisons of spike counts, in Figure 2 as in Figure 3, used the same non-parametric test, given the sample sizes involved. For the spinal picrotoxin experiment, where the drug itself shifts the pre-stimulation response, the two groups were compared by an analysis of covariance on log-transformed spike counts with the pre-stimulation response as covariate.

#### Histology

Contacts were compared with a chance level obtained by placing each neuron’s outline at 50 random positions in the same field. The proportion of neurons receiving at least one SST or GAD67 varicosity was compared with that random distribution using a one-sided binomial test, the alternative hypothesis being that contacts exceed chance. The chance level was obtained for each class separately; because the classes differed by less than two percentage points, a common level was used for the three of them. Contact densities per 10 µm of perimeter were normalised to the mean density obtained at the random positions and the resulting ratios were compared with 1 using a Wilcoxon matched-pairs signed rank test, the three classes being compared with one another using a Kruskal-Wallis test. Neuron classes — 5-HT (TPH2-positive), spinally projecting and double-labelled — were compared with Fisher’s exact test for proportions and with Mann-Whitney or Kruskal-Wallis tests for densities. The retrobead and Fluoro-Gold datasets were pooled after normalising densities to the mean random density of each dataset, because background EYFP labelling differed between them. For gephyrin, chance level was estimated by shifting the gephyrin map relative to the SST map through eight offsets. Analyses were run in Python (scikit-image, SciPy). The significance threshold was set at 0.05 and exact P values are reported in the figures.

## General

We thank PIV-expe for animal care, Bordeaux Imaging Center.

## Author contributions

P.F. C.H. and S.V. designed the study; J.V and F.A. performed the electrophysiological recordings, N.W. J.V. and F.A. performed surgery and behavior; R.B.B. performed the histology and the image analysis; J.V. analyzed the data; J.V. P.F. C.H. A.B. wrote the manuscript; all authors revised and approved it.”

## Data and materials availability

All data needed to evaluate the conclusions in the paper are present in the paper and/or the Supplementary Materials. The source data underlying every figure panel, the descriptive statistics and the full list of statistical tests are provided as Data S1 and Data S2.

## Supplementary figures

**Figure S1:**
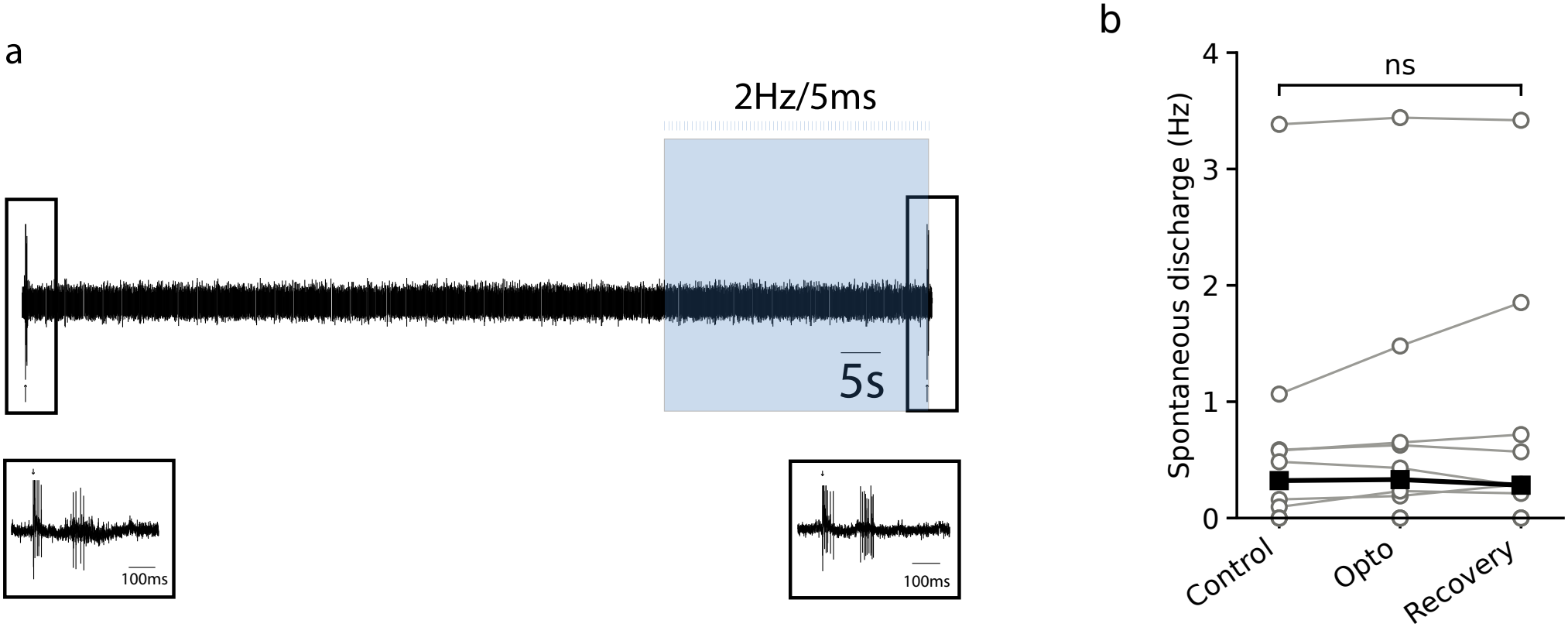
Optogenetic activation of SST^vlPAG^ neurons does not drive dorsal horn neurons directly. **a.** Representative continuous recording of a dorsal horn neuron before, during and after optogenetic activation of **SST^vlPAG^** neurons (488 nm, 2 Hz, 5 ms; shaded area). Insets: expanded segments taken before and during illumination. **b.** Spontaneous discharge frequency during the control, opto and recovery periods. Each line is one neuron, filled symbols are the median. 10 neurons from 7 mice. Friedman test followed by Dunn’s multiple comparison test (P = 0.16). ns, not significant. The absence of light-evoked spiking does not exclude a subthreshold depolarisation of these neurons, which extracellular recording cannot detect.

**Figure S2:**
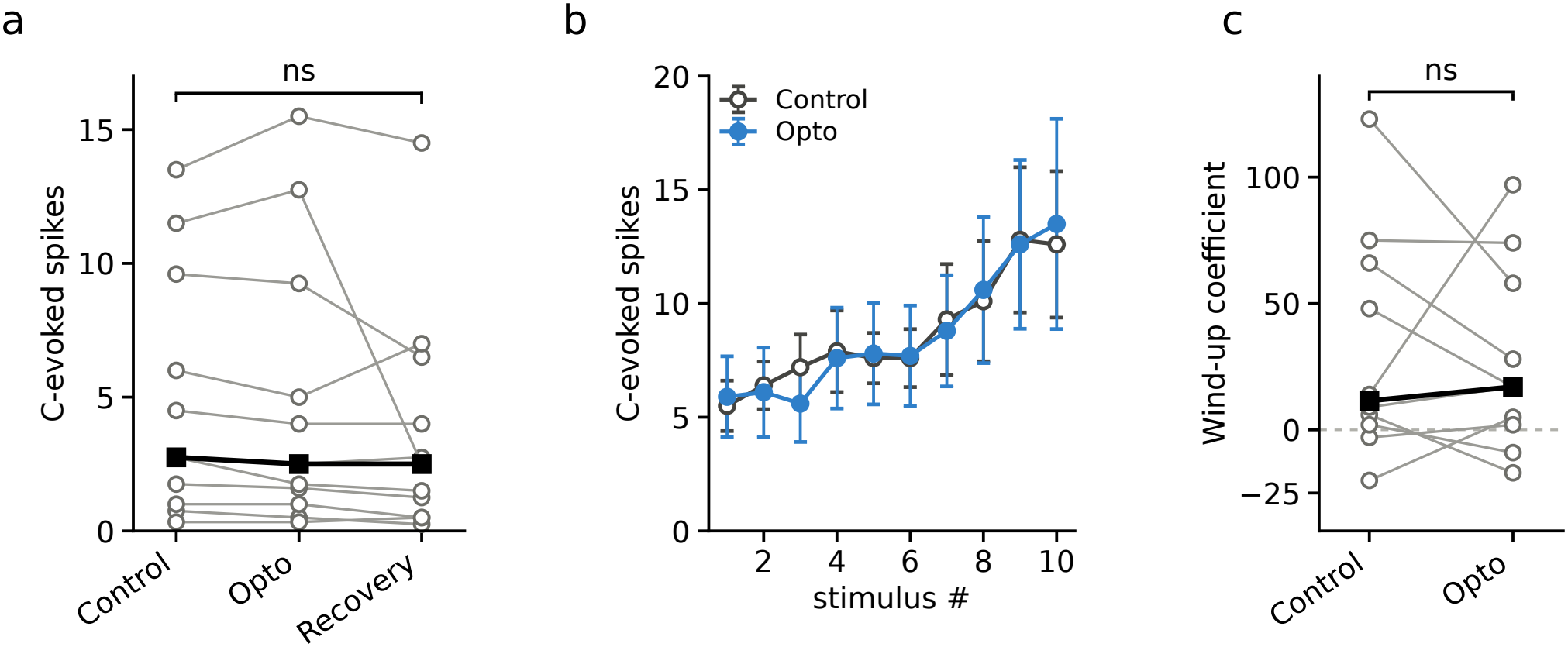
Optogenetic illumination of the vlPAG has no effect in GFP control mice. **a.** C-fibre-evoked spike count of dorsal horn neurons during the control, opto and recovery periods. **b.** C-fibre spike count during 1 Hz repetitive stimulation (wind-up), control and opto; mean ± SEM. **c.** Wind-up coefficient in the same neurons. Each line is one neuron, filled symbols are the median. a, 12 neurons from 5 mice, Friedman test (P = 0.16); b and c, 10 neurons from 9 mice, Wilcoxon matched-pairs signed rank tests. ns, not significant.

**Figure S3:**
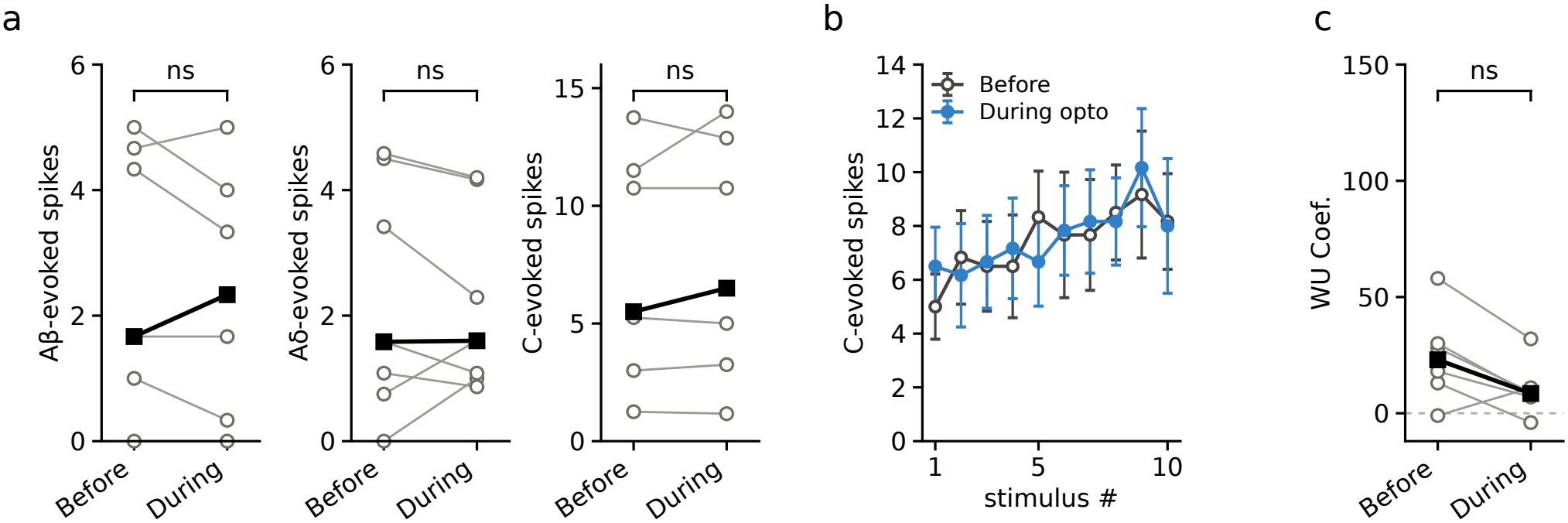
Optogenetic illumination of SST+ terminals in the NRM has no effect in GFP control mice. **a.** Spike counts in the Aβ (4–30 ms), Aδ (30–80 ms) and C (80–300 ms) latency windows evoked by a suprathreshold electrical stimulation of the hind paw, before and during illumination of the NRM; 7 neurons from 2 mice. b. C-fibre spike count of dorsal horn neurons during 1 Hz repetitive stimulation (wind-up) before and during illumination; mean ± SEM; 6 neurons from 2 mice. c. Wind-up coefficient in the same neurons as in b. Each line is one neuron, filled symbols are the median. Wilcoxon matched-pairs signed rank tests. ns, not significant.

**Figure S4:**
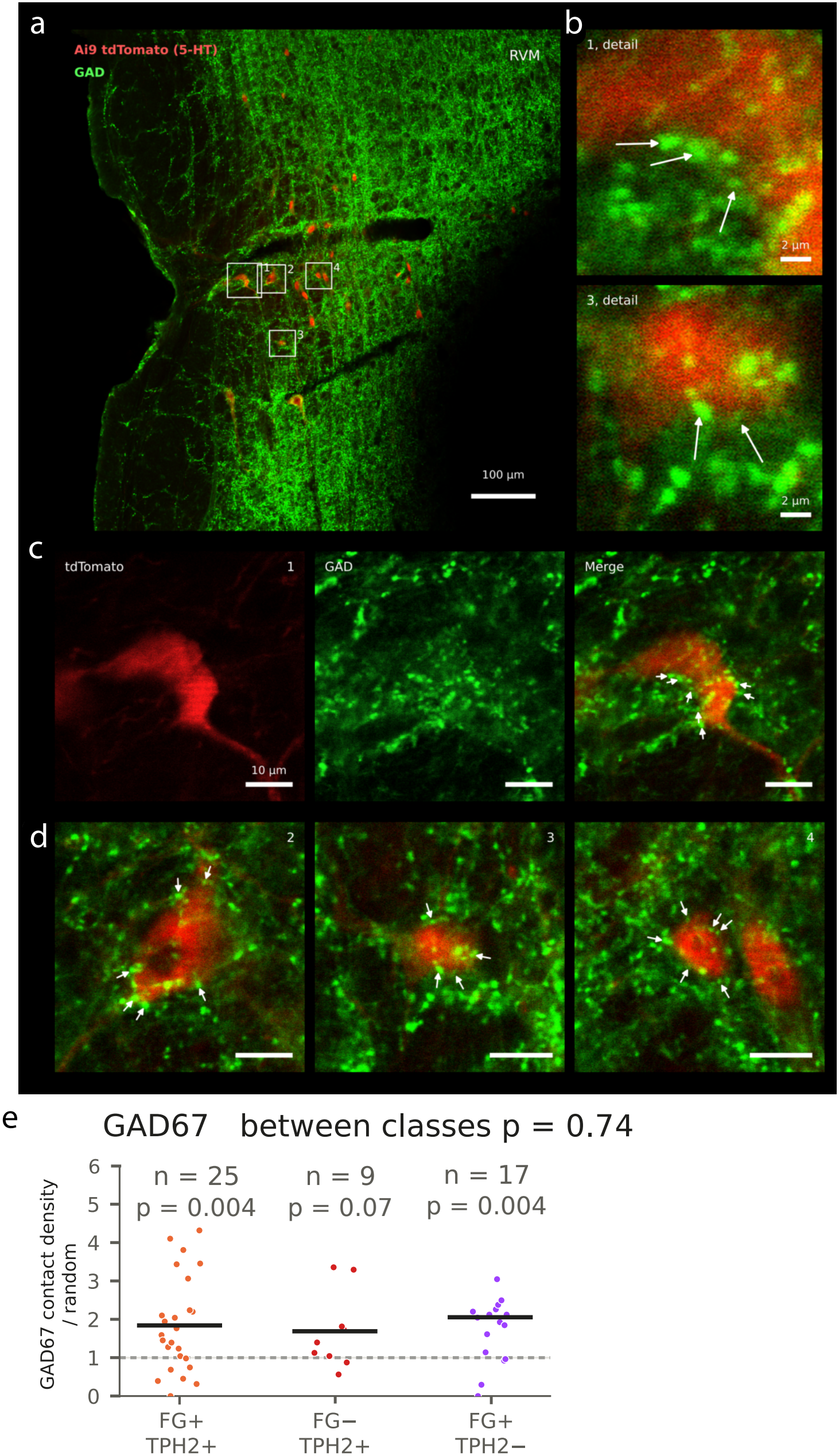
GABAergic terminals broadly innervate NRM neurons. a–d. GAD67 and TPH2 immunostaining in the NRM, showing GAD67-positive terminals apposed to TPH2-positive and to retrogradely labelled somata. Scale bars: 100 µm in a, 10 µm in b and in c, each shown as the two single channels and the merge, and 2 µm in d. **e.** GAD67 contact density per 10 µm of perimeter for spinally projecting 5-HT neurons, non-projecting 5-HT neurons and projecting non-5-HT neurons, each normalised to the density obtained with randomly placed outlines of the same shape, so that a value of 1 is the chance level (dashed line). Horizontal bars are group means. 51 neurons. Each class was compared with the chance level using a Wilcoxon matched-pairs signed rank test, and the three classes with one another using a Kruskal-Wallis test.

**Figure S5:**
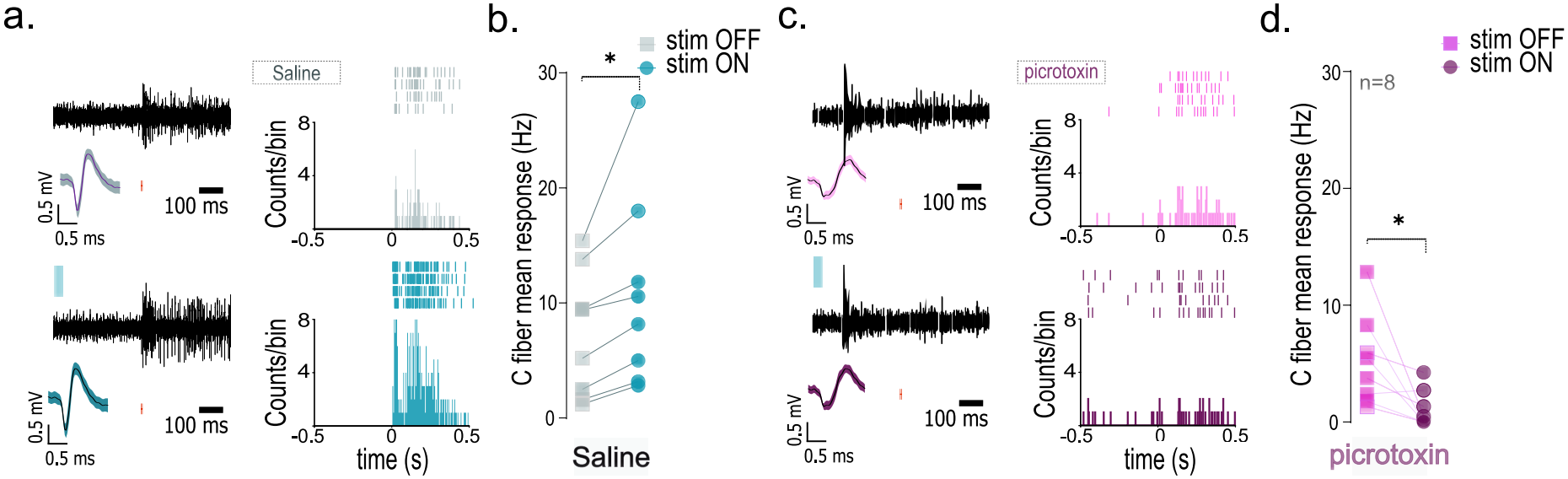
Picrotoxin in the NRM reverses the effect of SST^vlPAG^ activation on WDR neurons. **a.** Left: raw traces of a WDR neuron during a suprathreshold electrical stimulation, before (top) and during (bottom) activation of SST+ cells, after saline injection in the NRM. Right: peri-stimulus time histogram of the cumulative spike activity during repetitive electrical stimulation, before (top) and during (bottom) opto. **b.** C-fibre count per WDR neuron before and during opto, after saline. **c.** Same presentation as in a, after picrotoxin injection in the NRM. **d.** C-fibre count per WDR neuron before and during opto, after picrotoxin. b and d, 8 neurons each. Wilcoxon matched-pairs signed rank tests. *P<0.05, **P<0.01, ***P<0.001.

**Figure S6:**
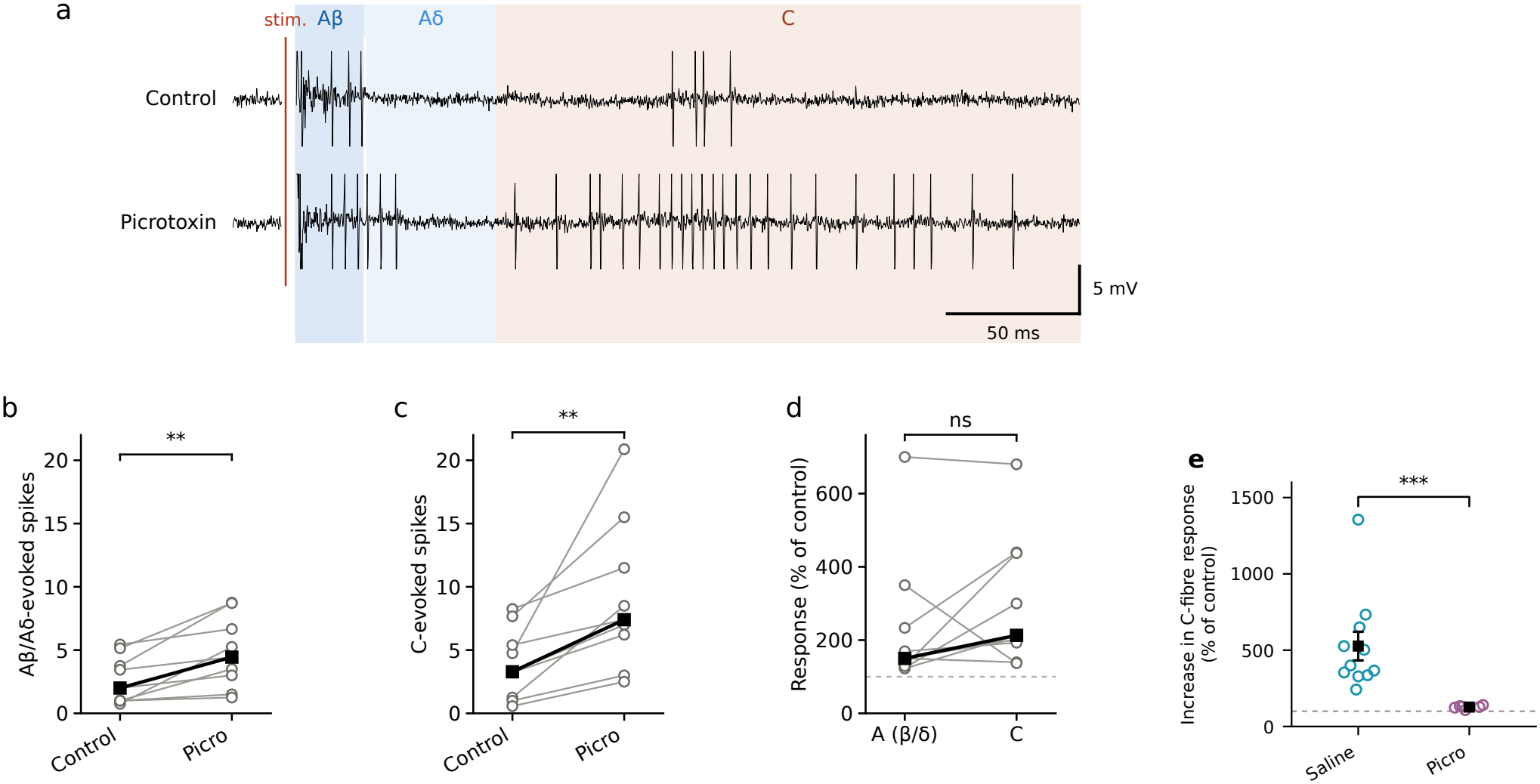
Spinal picrotoxin increases the responses of WDR neurons to peripheral stimulation. **a.** Representative raw traces of a WDR neuron during a suprathreshold electrical stimulation, before (Control) and after spinal application of picrotoxin. Shaded areas mark the Aβ, Aδ and C latency windows. b. Aβ/Aδ-evoked spike count before and after picrotoxin. c. C-fibre-evoked spike count before and after picrotoxin. d. Response expressed as percentage of control for the A (β/δ) and C components. Each line is one neuron, filled symbols are the median. e. Facilitation of the C-fibre response by SST^vlPAG^ photostimulation with 50 ms light pulses, expressed as percentage of the pre-stimulation response, after intrathecal saline (11 neurons) or spinal picrotoxin (6 neurons); open symbols are individual neurons and filled squares the mean with SEM. a-d, 9 neurons from 8 mice, Wilcoxon matched-pairs signed rank tests; e, Mann-Whitney test. **P<0.01, ***P<0.001; ns, not significant.

**Figure S7:**
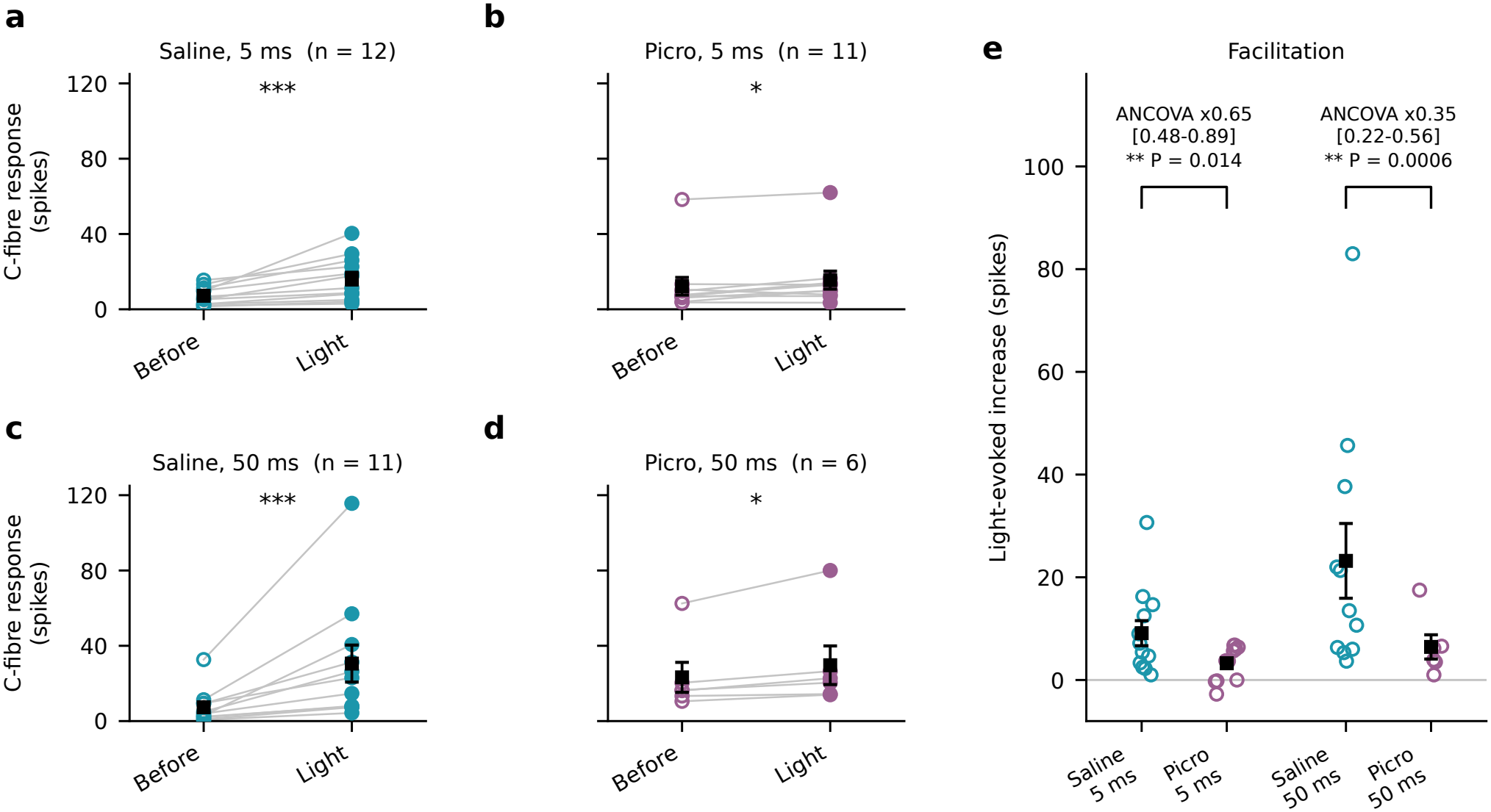
Absolute C-fibre spike counts underlying the facilitation shown in Figure 5f. a, b. C-fibre-evoked spike count in each recorded neuron before and during SST^vlPAG^ photostimulation with 2Hz/5 ms light pulses, after intrathecal saline (a) or spinal picrotoxin (b). c, d. The same with 2Hz/50 ms light pulses. e. Light-evoked increase in spike count for each drug condition and pulse duration; horizontal bars are means and whiskers SEM. Spinal picrotoxin raised the baseline C-fibre response, so the drug conditions were compared by an analysis of covariance on log-transformed counts with the pre-stimulation response as covariate: picrotoxin reduced the facilitation to 0.65 of its saline value (95% CI 0.48-0.89, P = 0.014) with 5 ms pulses and to 0.35 (0.22-0.56, P = 0.0006) with 50 ms pulses. Photostimulation increased the response in every condition (Wilcoxon matched-pairs signed rank test). 12 and 11 neurons with 5 ms pulses, 11 and 6 neurons with 50 ms pulses, all wide-dynamic-range. *P<0.05; ***P<0.001.

**Figure S8:**
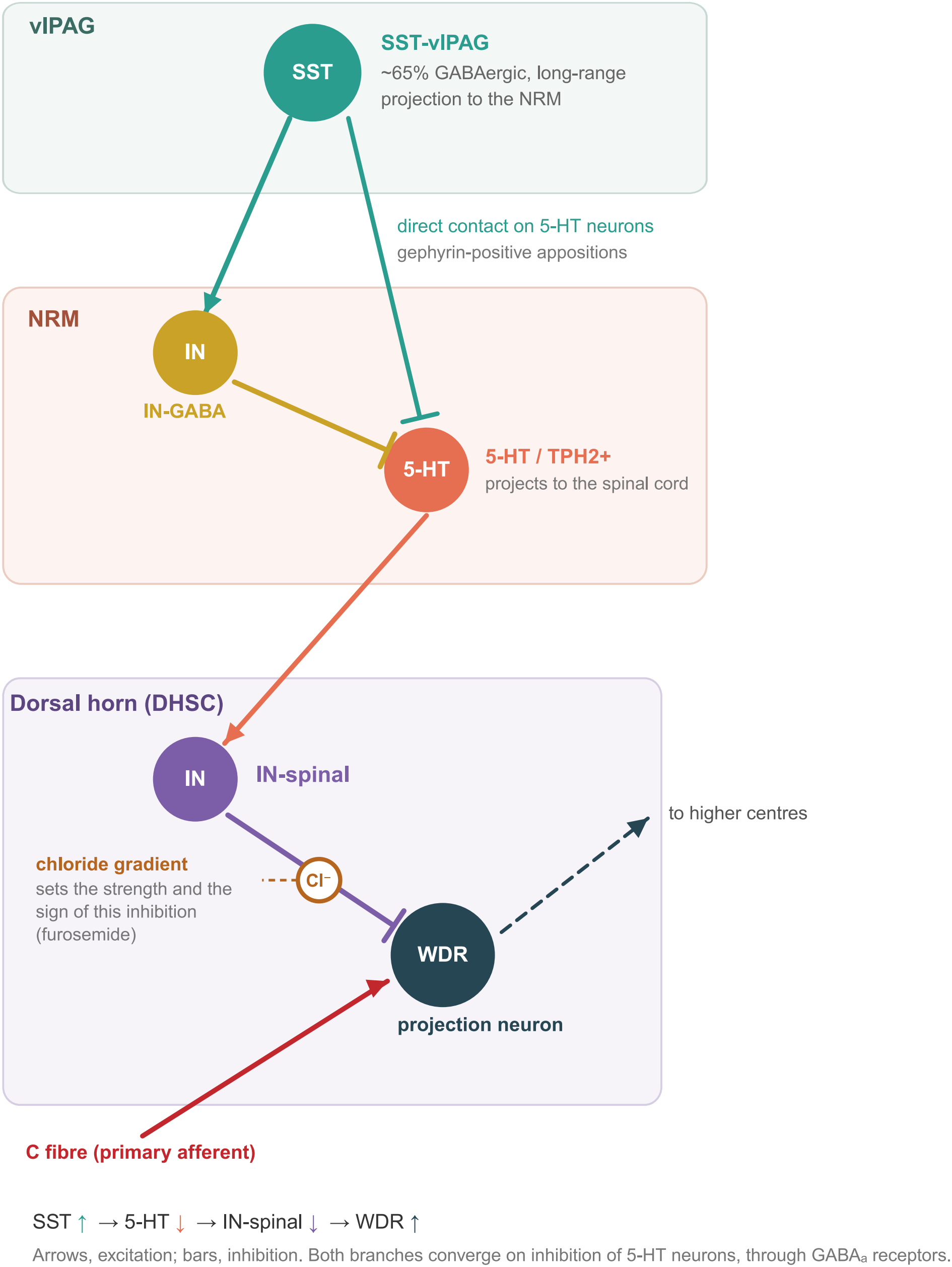
Model of the SST^vlPAG^ to NRM to dorsal horn pathway. SST^vlPAG^ neurons, approximately 65% GABAergic, project to the NRM, where the GABAergic majority contacts spinally projecting 5-HT neurons directly at gephyrin-positive appositions while a glutamatergic minority drives local GABAergic interneurons. Both branches converge on inhibition of 5-HT neurons and both act through GABAA receptors, which is why picrotoxin in the NRM does not separate them. Serotonergic output engages spinal inhibitory interneurons, so inhibiting it disinhibits WDR neurons and facilitates C-fibre transmission. The chloride gradient of dorsal horn neurons sets the strength, and ultimately the sign, of that spinal inhibition: when it is disrupted by furosemide the same chain lowers rather than raises WDR output, and activation of SST^vlPAG^ neurons becomes analgesic. Arrows denote excitation and bars inhibition.

## References

1. Basbaum, A. I. & Fields, H. L. Endogenous pain control systems: brainstem spinal pathways and endorphin circuitry. Annu. Rev. Neurosci. 7, 309–338 (1984).

2. Heinricher, M. M., Tavares, I., Leith, J. L. & Lumb, B. M. Descending control of nociception: specificity, recruitment and plasticity. Brain Res. Rev. 60, 214–225 (2009).

3. Butler, R. K. & Finn, D. P. Stress-induced analgesia. Prog. Neurobiol. 88, 184–202 (2009).

4. Ploghaus, A. et al. Exacerbation of pain by anxiety is associated with activity in a hippocampal network. J. Neurosci. 21, 9896–9903 (2001).

5. Ossipov, M. H., Morimura, K. & Porreca, F. Descending pain modulation and chronification of pain. Curr. Opin. Support. Palliat. Care 8, 143–151 (2014).

6. Todd, A. J. Neuronal circuitry for pain processing in the dorsal horn. Nat. Rev. Neurosci. 11, 823–836 (2010).

7. Millan, M. J. Descending control of pain. Prog. Neurobiol. 66, 355–474 (2002).

8. Zeilhofer, H. U., Wildner, H. & Yévenes, G. E. Fast synaptic inhibition in spinal sensory processing and pain control. Physiol. Rev. 92, 193–235 (2012).

9. Coull, J. A. M. et al. Trans-synaptic shift in anion gradient in spinal lamina I neurons as a mechanism of neuropathic pain. Nature 424, 938–942 (2003).

10. Coull, J. A. M. et al. BDNF from microglia causes the shift in neuronal anion gradient underlying neuropathic pain. Nature 438, 1017–1021 (2005).

11. Chen, Q. & Heinricher, M. M. Shifting the balance: how top-down and bottom-up input modulate pain via the rostral ventromedial medulla. Front. Pain Res. 3, 932476 (2022).

12. Cai, Y.-Q., Wang, W., Hou, Y.-Y. & Pan, Z. Z. Optogenetic activation of brainstem serotonergic neurons induces persistent pain sensitization. Mol. Pain 10, 70 (2014).

13. Samineni, V. K. et al. Divergent modulation of nociception by glutamatergic and GABAergic neuronal subpopulations in the periaqueductal gray. eNeuro 4, ENEURO.0129–16.2017 (2017).

14. Rudy, B., Fishell, G., Lee, S. & Hjerling-Leffler, J. Three groups of interneurons account for nearly 100% of neocortical GABAergic neurons. Dev. Neurobiol. 71, 45–61 (2011).

15. Duan, B. et al. Identification of spinal circuits transmitting and gating mechanical pain. Cell 159, 1417–1432 (2014).

16. Winke, N. et al. Midbrain somatostatin-expressing cells control pain-suppression during defensive states. eLife 14, RP106826 (2026).

17. Zhang, Y., Huang, X., Xin, W.-J., He, S., Deng, J. & Ruan, X. Somatostatin neurons from periaqueductal gray to medulla facilitate neuropathic pain in male mice. J. Pain 24, 1020–1029 (2023).

18. Cortes-Altamirano, J. L. et al. 5-HT1, 5-HT2, 5-HT3 and 5-HT7 receptors and their role in the modulation of pain response in the central nervous system. Curr. Neuropharmacol. 16, 210–221 (2018).

19. Grivet, Z. et al. Nucleus raphe magnus serotonin neurones bidirectionally control spinal nociceptive transmission in mice. Br. J. Anaesth. 137, 193–209 (2026).

20. Suzuki, R., Morcuende, S., Webber, M., Hunt, S. P. & Dickenson, A. H. Superficial NK1-expressing neurons control spinal excitability through activation of descending pathways. Nat. Neurosci. 5, 1319–1326 (2002).

21. Aby, F. et al. Switch of serotonergic descending inhibition into facilitation by a spinal chloride imbalance in neuropathic pain. Sci. Adv. 8, eabo0689 (2022).

22. Herrero, J. F., Laird, J. M. A. & López-García, J. A. Wind-up of spinal cord neurones and pain sensation: much ado about something? Prog. Neurobiol. 61, 169–203 (2000).

23. Tan, L. L. et al. A pathway from midcingulate cortex to posterior insula gates nociceptive hypersensitivity. Nat. Neurosci. 20, 1591–1601 (2017).

24. Tan, L. L. et al. Gamma oscillations in somatosensory cortex recruit prefrontal and descending serotonergic pathways in aversion and nociception. Nat. Commun. 10, 983 (2019).

25. Huang, J. et al. A neuronal circuit for activating descending modulation of neuropathic pain. Nat. Neurosci. 22, 1659–1668 (2019).

26. Tovote, P. et al. Midbrain circuits for defensive behaviour. Nature 534, 206–212 (2016).

27. Rudomin, P. & Schmidt, R. F. Presynaptic inhibition in the vertebrate spinal cord revisited. Exp. Brain Res. 129, 1–37 (1999).

28. Delpire, E. et al. Further optimization of the K–Cl cotransporter KCC2 antagonist ML077: development of a highly selective and more potent in vitro probe. Bioorg. Med. Chem. Lett. 22, 4532–4535 (2012).

29. Gagnon, M. et al. Chloride extrusion enhancers as novel therapeutics for neurological diseases. Nat. Med. 19, 1524–1528 (2013).

30. Lavertu, G., Côte, S. L. & De Koninck, Y. Enhancing K–Cl co-transport restores normal spinothalamic sensory coding in a neuropathic pain model. Brain 137, 724–738 (2014).

31. Loyd, D. R., Wang, X. & Murphy, A. Z. Sex differences in µ-opioid receptor expression in the rat midbrain periaqueductal gray are essential for eliciting sex differences in morphine analgesia. J. Neurosci. 28, 14007–14017 (2008).

32. Loyd, D. R. & Murphy, A. Z. The role of the periaqueductal gray in the modulation of pain in males and females: are the anatomy and physiology really that different? Neural Plast. 2009, 462879 (2009).

33. Sorge, R. E. et al. Different immune cells mediate mechanical pain hypersensitivity in male and female mice. Nat. Neurosci. 18, 1081–1083 (2015).

34. Mapplebeck, J. C. S. et al. Chloride dysregulation through downregulation of KCC2 mediates neuropathic pain in both sexes. Cell Rep. 28, 590–596 (2019).

35. Lau, B. K. & Vaughan, C. W. Descending modulation of pain: the GABA disinhibition hypothesis of analgesia. Curr. Opin. Neurobiol. 29, 159–164 (2014).

36. Ferrini, F. et al. Morphine hyperalgesia gated through microglia-mediated disruption of neuronal Cl− homeostasis. Nat. Neurosci. 16, 183–192 (2013).

37. Finnerup, N. B. et al. Pharmacotherapy for neuropathic pain in adults: a systematic review and meta-analysis. Lancet Neurol. 14, 162–173 (2015).

38. Bonin, R. P., Bories, C. & De Koninck, Y. A simplified up-down method (SUDO) for measuring mechanical nociception in rodents using von Frey filaments. Mol. Pain 10, 26 (2014).

